# Benthic eDNA bioindicators show convergent signatures of pollution and habitat restoration in Southern California estuaries

**DOI:** 10.64898/2026.11.29.770009

**Authors:** Mirayana Marcelino-Barros, Tiago José Pereira, Eric D. Stein, Jillian C. Tupitza, Susanna Theroux, Holly M. Bik

## Abstract

Estuaries are key coastal habitats and highly productive ecosystems that are under increasing threats from anthropogenic impacts worldwide. Biodiversity is integral to ecosystem functioning, and traditional biomonitoring approaches in estuaries have relied on biotic indexes specific to vertebrates (fish, birds) and macroinvertebrates (arthropods, molluscs, annelids). However, very few species are adapted to cope with dynamic environmental gradients in brackish habitats, and even pristine estuaries can exhibit low environmental quality scores–a phenomenon known as the “estuarine quality paradox”. High-throughput environmental DNA (eDNA) sequencing approaches focused on microeukaryote taxa thus offer a promising new tool to help overcome this longstanding challenge in estuarine biomonitoring. Here we apply a comprehensive 18S rRNA eDNA metabarcoding approach to examine benthic microeukaryote community assemblages across four estuaries in Southern California subjected to annual biomonitoring as part of an ongoing habitat restoration project at San Dieguito Lagoon in Del Mar, California. Our results reveal clear benthic eDNA signatures of restored estuarine habitats, with bioindicator ASVs and community patterns at San Dieguito similar to another reference site (Tijuana Estuary) exhibiting heavy metal pollution. Restored and polluted estuaries both exhibited low relative abundance of nematodes and polychaetes in eDNA data, consistent with traditional biomonitoring datasets showing low macroinvertebrate density and richness at these two sites. ALDEx2 differential abundance analyses further revealed a common set of bioindicator ASVs indicative of disturbed estuaries, namely two diatom families (Mediophyceae and Bacillariophyceae), three nematode genera (*Terschellingia*, *Daptonema*, and *Sabatieria*), Podocopida (an order of ostracods), and gastrotrichs within the order Chaeotonotida. Surprisingly, habitat restoration at San Dieguito led to the highest alpha diversity out of all four estuaries, suggesting that some ecological metrics are not a reliable indicator of ecosystem health. Taken together, these results support the utility of benthic eDNA metabarcoding approaches as a powerful tool for assessing anthropogenic impacts in estuaries.

## Introduction

Estuaries are globally important coastal habitats that provide critical ecosystem services to humans, including carbon storage, water purification, nutrient cycling, storm buffers, and nurseries for commercially important fish and invertebrate species (Day et al., 2012; Savage et al., 2012). Biodiversity is a key component of these ecosystem services, making estuarine habitats one of the most productive ecosystems on Earth (Day et al., 2012). Humans have settled within and around estuaries for tens of thousands of years, and now many estuaries worldwide are located near dense urban areas, resulting in increasing threats from eutrophication, pollution, and coastal development (Day et al., 2012). Anthropogenic impacts steadily degrade environmental conditions within estuaries, often altering both physical and chemical conditions in the sediments and water column (Chariton et al., 2015; J. R. Davis & Koop, 2006). Habitat loss and fragmentation, introduction of non-native species, and overexploitation of fisheries can significantly alter estuarine biodiversity and impact biota across different size scales, from microbes up to large mobile vertebrates (Day et al., 2012; Reed & Martiny, 2013; Schratzberger & Ingels, 2017).

Unfortunately, evaluating estuarine biodiversity poses a significant challenge even in relatively pristine habitats because of the “estuarine quality paradox” (Dauvin, 2007; Elliott & Quintino, 2007). Estuaries are dynamic systems that experience a high degree of spatial and temporal variability, undergoing daily fluctuations in salinity, temperature, water flow, and oxygen availability during tidal cycles (Day et al., 2012; Elliott & Quintino, 2007). This wide range of natural stressors poses a significant challenge for the colonization and persistence of organisms within estuaries. As a consequence, species richness and overall alpha diversity metrics are typically much lower in estuaries compared to fully marine environments or freshwater aquatic habitats (Elliott & McLusky, 2002; McLusky & Elliott, 2004; Whitfield et al., 2012). Furthermore, many estuarine species exhibit opportunistic life strategies (similar to pollution-tolerant species) to cope with the constantly shifting environmental conditions. As a result, traditional biomonitoring approaches that utilize macrofauna species inventories and life history scores are inadequate for monitoring estuarine biodiversity (Day et al., 2012; Singer et al., 2023). Even pristine estuaries will return low environmental quality scores calculated from these biotic and ecological indexes–and this inherent contradiction represents the crux of the “estuarine quality paradox” (Dauvin, 2007; Elliott & Quintino, 2007). Thus, monitoring estuarine biodiversity remains a major challenge, and there is a critical need for new ways to track environmental quality and faunal responses in the face of increasing anthropogenic stressors.

In recent years, environmental DNA (eDNA) methods have gained increasing traction as a rapid biomonitoring tool for aquatic ecosystems (Deiner et al., 2017; Nagarajan et al., 2022; Pawlowski et al., 2021; Takahashi et al., 2023). The vast majority of these eDNA studies have focused on water sampling for biomonitoring assessments in lentic/lotic or fully marine ecosystems, with an emphasis on detecting macroinvertebrate and vertebrate species and benchmarking eDNA tools against traditional biomonitoring approaches. In estuaries, eDNA studies are much more limited and have been applied for more sensitive detections of endangered species (Hunter et al., 2018; Schmelzle & Kinziger, 2016), as well as assessment of how salinity and water flow impact the recovery of eDNA-derived species assemblages (Kelly et al., 2018; Sanches & Schreier, 2020; Schwentner et al., 2021; Serrano et al., 2026). In addition, a handful of benthic eDNA studies have illustrated the promise of sediment metabarcoding approaches for predicting the ecological condition of estuaries and providing a distinct but important complement to estuarine water eDNA samples (Chariton et al., 2010, 2015; Pansu et al., 2025). Benthic meiofauna assemblages (microbial eukaryotes with a body size <1mm such as nematodes, tardigrades, kinorhynchs, and protist groups including foraminifera (Bik et al., 2012; Martínez et al., 2025)) may be especially useful for overcoming the “estuarine quality paradox”. For example eDNA approaches focused on microeukaryotes have been shown to outperform traditional macrofauna morphological indexes in salmon aquaculture biomonitoring (Stoeck et al., 2018) and highlight specific microeukaryotic bioindicator taxa indicative of estuarine environmental conditions or pollution levels (Chariton et al., 2010, 2015; Singer et al., 2023; Suzzi et al., 2023). Meiofaunal species are adapted to infaunal lifestyles within the sediment matrix, exhibiting rapid generation times, high abundance, high fecundity, and a lack of dispersive larval or propagule stages (Martínez et al., 2025; Ridall & Ingels, 2021). Nematodes in particular have been touted as ideal bioindicator taxa owing to the well-documented effects of pollution and organic enrichment on benthic nematode assemblages (Ridall & Ingels, 2021), with eDNA now offering a major advantage in overcoming the time-consuming and labor-intensive work needed for morphological community assessments of meiofauna (Bik et al., 2012; Creer et al., 2016). For advancing eDNA biomonitoring approaches in estuaries, there is a critical need to carry out additional benthic studies representative of diverse geographic regions (as most studies to date have been conducted in Australia or Europe), and further investigate the utility of meiofaunal bioindicators of ecosystem health.

In Southern California, the San Onofre Nuclear Generating Station Mitigation Monitoring Program (SONGS MMP) represents an ideal case study for evaluating the effect of benthic eDNA approaches targeting microbial eukaryotes as a complement to traditional estuarine biomonitoring. The SONGS MMP carries out annual sampling across four estuaries located in the Southern California Bight: one undergoing habitat restoration (San Dieguito Lagoon) and three other “pristine” ecosystems that serve as reference estuaries for biomonitoring (Carpinteria Salt Marsh, Mugu Lagoon, and Tijuana Estuary). The SONGS MMP originated in 1991, when environmental mitigation requirements were mandated to offset ongoing impacts to marine life resulting from nuclear power plant operations, namely entrainment of fish, larvae, and eggs from seawater intake systems and degradation of nearby giant kelp forest habitats (Beheshti et al., 2026). The California Coastal Commission mandated that Southern California Edison (the operator of the SONGS utility) create or sustainably restore a minimum of 150 acres of coastal wetland as out-of-kind mitigation for fish losses and other ecosystem impacts. San Dieguito Lagoon in Del Mar, California was chosen as the site for wetland restoration, resulting in a large-scale civil engineering project that converted agricultural land and a World War II airfield back into a tidal estuary (Beheshti et al., 2026). The SONGS MMP is run independently through the University of California, Santa Barbara, where field crews conduct yearly sampling and measure annual performance standards established for the ecosystem functioning of San Dieguito Lagoon. Monitoring efforts began at San Dieguito in 2012 and consist of absolute and relative performance standards (Beheshti et al., 2026). Absolute performance standards are measured only at San Dieguito, and this ecosystem health assessment includes measurements of tidal flushing and volume, erosion and sedimentation rates, habitat area targets, plant reproduction, and presence of exotic species. Relative performance standards compare restoration efforts at San Dieguito against the three nearby reference estuaries (Carpinteria Salt Marsh, Mugu Lagoon, and Tijuana Estuary) and consist of measurements for water quality, algal cover, vegetation cover, *Spartina* canopy, food chain support to birds (quantification of shorebird foraging), as well as the density and richness of bird, fish, and macroinvertebrate communities. Multi-year running averages are subsequently calculated to determine whether restored habitats in San Dieguito show performance standards similar to other natural estuaries in the region. To date, the SONGS MMP has never integrated eDNA approaches or assessment of benthic meiofaunal communities into ongoing biomonitoring efforts.

In this study, we used a benthic eDNA metabarcoding approach (V1/V2 region of the 18S rRNA gene) to examine sediment microeukaryote assemblages across the four Southern California estuaries subjected to annual monitoring as part of the SONGS MMP. We utilized a rigorous sampling scheme that included 12 sites in each estuary and spanned two distinct habitat types (six main channel and six tidal creek sites per estuary), including biological replicate sediment cores (three per site) as well as downstream DNA extraction and technical PCR replicates. The resulting 18S eDNA dataset was used to comprehensively assess benthic estuarine biodiversity and test the following hypotheses: 1) Ongoing habitat restoration in San Dieguito Lagoon would be apparent in benthic eDNA signatures, and microeukaryote eDNA patterns would be consistent with larger trends observed in annual SONGS MMP biomonitoring efforts, and 2) Estuarine microhabitats (main channel versus tidal creek) play an important role in the spatial structuring of microeukaryote assemblages. Our overarching goal was to assess the utility of benthic eDNA approaches in a longstanding regional monitoring program as a rapid method that can complement traditional biotic indexes and habitat assessments focused on bird, fish, macroinvertebrate, and plant communities.

## Materials and Methods

### Study Area and Sample Collection

This study was carried out in conjunction with the SONGS MMP administered through the University of California, Santa Barbara. Benthic sampling was carried out in Autumn 2019 across four estuarine ecosystems within the Southern California Bight (**Figure 1**): Carpinteria Salt Marsh, Mugu Lagoon, San Dieguito Lagoon, and Tijuana Estuary. Sediment sampling for eDNA was carried out within the same time period as the SONGS MMP fieldwork for annual data collections, in order to capture similar spatio-temporal trends as traditional biomonitoring methods. Following SONGS MMP standard protocols, we sampled twelve sites spanning two habitat types within each estuary, main channel (MC) and tidal creeks (TC). At each site, three replicate sediment cores were collected using sterile 50 ml Falcon tubes (internal diameter 2.7 cm) pushed into the upper 2–5 cm of sediment. A total of 144 eDNA sediment cores were collected across all four estuaries. To characterize sediment properties at each site, three additional large push cores were collected using an acrylic tube (10cm x 10cm) and transferred to a one-gallon Ziploc bag. All samples were kept on ice in the field and during transport back to the University of California, Riverside, and subsequently transferred to −80 °C freezers.

**Figure 1:**
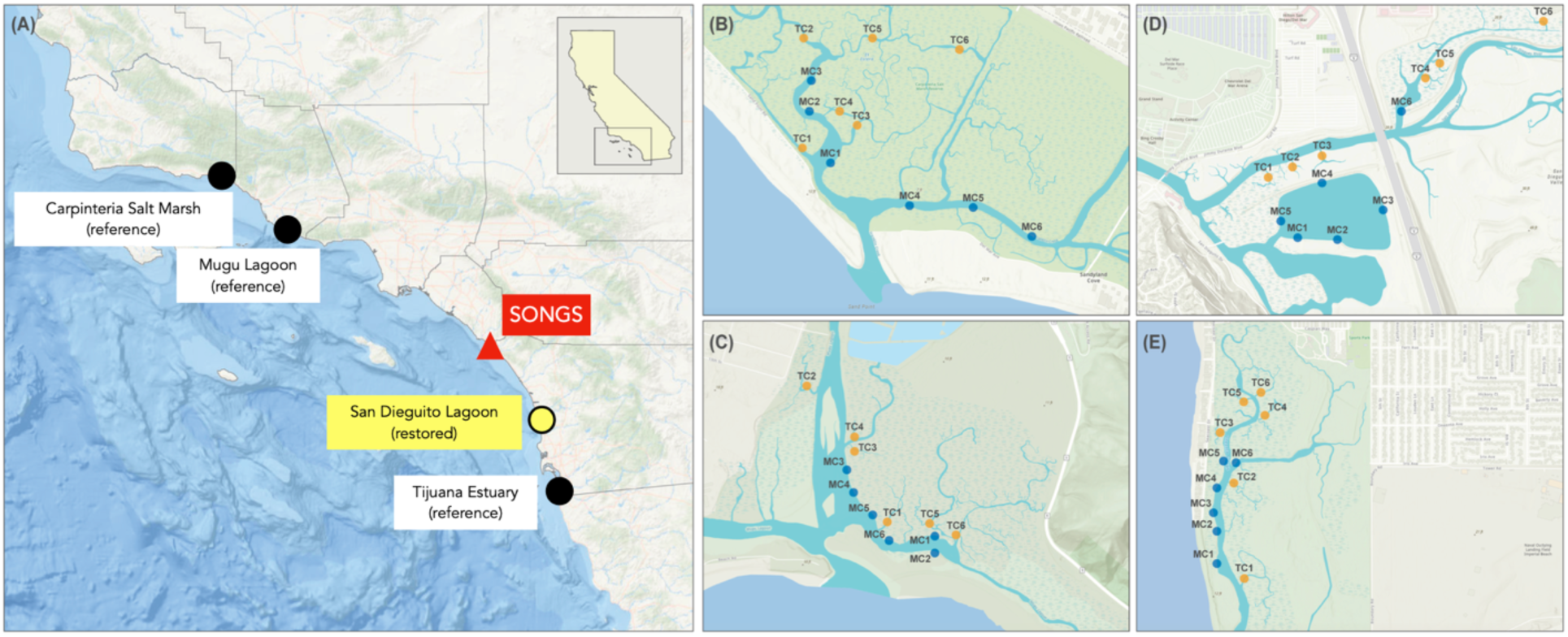
Benthic eDNA sampling sites spanning four estuaries in the SONGS MMP. **A)** Location of four estuarine systems in the Southern California Bight. Ongoing habitat restoration is occurring in the San Dieguito Lagoon (yellow circle) as mandated by the permitting conditions for the San Onofre Nuclear Generating Station (SONGS; red triangle). Black circles correspond to three reference estuaries used for ecosystem function comparisons. **B-E)** Spatial distribution of sampling sites within each estuary: Carpinteria Salt Marsh (B), Mugu Lagoon (C), San Dieguito Lagoon (D), and Tijuana Estuary (E). Sampling locations were classified as a main channel (MC; blue) or tidal creek (TC; orange). Six sites per habitat were sampled in each estuary, and three replicate sediment push cores were collected at each site.

Sediment cores for environmental analyses were shipped on dry ice to the Agricultural and Environmental Services Laboratories at the University of Georgia. The following environmental properties were characterized at each estuarine sampling site (**Table S1**): pH, cation exchange capacity (CEC), total organic carbon (TOC), total nitrogen (TN), sediment composition (percent sand, silt, and clay), and concentrations of trace and major elements (including Calcium, Cadmium, Chromium, Copper, Phosphorus, Lead, and Zinc). These variables were used to contextualize eDNA-derived biodiversity patterns and assess relationships between environmental drivers and community structure.

### DNA Extraction and Metabarcoding

DNA was extracted in triplicate from all 144 sediment samples using the Zymo Quick-DNA Fecal/Soil Microbe MidiPrep kit (Catalogue No.: D6110, Zymo Research Corp, Irvine, CA) following the manufacturer’s protocol. Extraction kit blanks were processed alongside samples as a checkpoint for potential contamination. Benthic eDNA metabarcoding data was generated using a ∼400bp amplicon of the hypervariable V1/V2 region of the 18S rRNA gene, using the F04/R22 primer set (Creer et al., 2010). This primer set is optimized for recovery of nematodes and other metazoan meiofauna (recovering >20 animal phyla), and also recovers a diversity of other microeukaryote taxa across many protist and fungal clades. Metabarcoding PCRs were performed in triplicate for each DNA extraction, with each 25 μL reaction containing 5 μL of DNA template, 2 μL of primer combo (10 μM), 10 μL of 2X Platinum Hot Start PCR Master Mix (Thermo Fisher Scientific), and 8 μL of nuclease-free water. PCRs were performed in batches (PCR plates with 96 samples), and each plate included positive controls (ZymoBIOMICS Microbial Community Standard, Zymo Research) and negative controls (nuclease-free water). Thermal cycling conditions consisted of an initial denaturation at 94 °C for 3 min, followed by 35 cycles of 94 °C for 45 s, 50 °C for 60 s, and 72 °C for 90 s, with a final extension step at 72 °C for 10 min. All reactions were performed under sterile conditions in a laminar-flow hood, decontaminated daily with bleach and UV exposure.

Amplification success was verified by running PCR products on a 1% agarose gel to confirm the presence of bands of the expected ∼400bp amplicon size. PCR products were purified using AMPure XP magnetic beads (Beckman Coulter, CA, USA) following the manufacturer’s instructions, and DNA concentrations were subsequently quantified using a Qubit® 3.0 Fluorometer with the dsDNA High Sensitivity Assay Kit (Thermo Fisher Scientific). Libraries were equimolarly pooled based on DNA concentrations determined through photospectropic measures of SYBR green and with average fragment size quantified with an Advanced Analytical Fragment Analyzer. A 0.8x volume bead clean-up was performed on the final pool using Omega BIO-TEK Mag-Bind TotalPure NGS clean-up beads. The final pool was quantified with Qubit version 4 and using qPCR (KAPA Library Quant Kit), which was performed on a Roche LightCycler 480 II. Analysis of fluorescent data was performed in the LightCycler 480 software version 1.5.1.62 SP3, and the distribution of DNA fragment sizes was quantified with an Advanced Analytical Fragment Analyzer. The pooled libraries were sequenced at the Georgia Genomics and Bioinformatics Core on an Illumina NextSeq 2000 using an Illumina NextSeq 2000 P1 XLEAP-SBS 600 cycles reagent kit, which produces 300bp paired-end reads. All DNA extraction blank samples, PCR negative controls, and PCR positive controls were included in two Illumina sequencing runs.

### Illumina Data Processing and Taxonomic Assignment

Raw Illumina sequence data were processed using QIIME2 (Bolyen et al., 2019). Primer sequences were trimmed using cutadapt (Martin, 2011), and reads were quality-filtered prior to denoising with DADA2 (Callahan et al., 2016), which performed error correction, chimera removal, and inference of amplicon sequence variants (ASVs). Forward and reverse reads were truncated at 300 bp and 280 bp, respectively, based on quality score profiles. Only high-quality, non-chimeric ASVs were retained for downstream analyses. Potential contaminants were subsequently identified using the *decontam* package in R (N. M. Davis et al., 2018) with a prevalence-based approach (threshold = 0.5), comparing extraction blanks, PCR negatives, and true samples. ASVs with fewer than 500 total reads across the dataset were removed to minimize spurious diversity.

ASV taxonomic assignments were carried out using the BLAST algorithm against a manually curated version of the SILVA 138 SSURef NR99 database (De Santiago et al., 2025) containing an expanded set of reference DNA barcodes for nematodes and corrected taxonomic strings for key meiofauna phyla. ASV taxonomic assignments were determined using consensus taxonomy assignments (0.51 consensus threshold) derived from the top three BLAST hits, which has been shown to provide optimal assignments for benthic meiofauna at the family and genus level (De Santiago et al., 2025). Non-target ASVs (sequences assigned to Humans, as well as any ASVs returned as “unassigned” that lacked any taxonomy assignment) and singleton ASVs were removed prior to downstream analysis.

### Ecological and Statistical Analyses

Downstream analyses were conducted in R version 4.5.1 (R Core Team, 2025) using the final contaminant-filtered ASV table, taxonomy mapping file, and sample metadata. Initial ecological analyses were performed primarily with *phyloseq* (McMurdie & Holmes, 2013) and *vegan* (Oksanen et al., 2026), with additional data visualizations carried out using *ggplot2*, *ggh4x*, and *ggpubr* (Kassambara, 2026; van den Brand, 2025; Wickham, 2016). Metabarcoding technical replicates (DNA extraction and PCR replicates) were retained for initial data visualizations as an additional quality-control measure, and these replicates were then merged for subsequent community diversity and statistical analyses.

A number of ecological metrics were used to infer benthic community structure and diversity from 18S eDNA metabarcoding data. Community structure was analyzed using Hellinger-transformed ASV abundances. Bray-Curtis dissimilarities were calculated from the transformed ASV table and used for ordination and multivariate statistical testing. Non-metric multidimensional scaling (nMDS) was used to visualize differences in benthic eDNA community structure across estuaries and habitats. Permutational multivariate analysis of variance (PERMANOVA) (Anderson et al., 2008) was used to test for the effects of estuary, habitat, and the estuary x habitat interaction on benthic eDNA communities. Pairwise PERMANOVA comparisons were performed among estuaries, and habitat effects were evaluated within each estuary; *p*-values from pairwise tests were adjusted for multiple comparisons using the Benjamini-Hochberg correction. Exploratory analyses of within-estuary heterogeneity were also performed using pairwise Bray-Curtis dissimilarities and beta-dispersion calculated as distance to group centroid. Distance-based redundancy analysis (dbRDA) was used to evaluate relationships between community structure and sediment environmental variables. Prior to constrained ordination using dbRDA, highly correlated environmental variables were removed based on a Pearson correlation threshold (>= 0.9) to reduce redundancy among predictors.

Alpha diversity metrics were calculated using observed ASV richness, Shannon diversity, Inverse Simpson diversity, and Evenness. Alpha diversity metrics were compared among estuaries and between habitats using aligned rank transform (ART) ANOVA models, since eDNA datasets violate assumptions required for standard parametric ANOVA. Models included estuary, habitat, and the estuary × habitat interaction as fixed effects. Pairwise estuary comparisons were performed for each alpha diversity metric, with *p*-values adjusted using the Benjamini-Hochberg method. Taxonomy bar charts and bar plots were additionally constructed to visualize microeukaryote assemblages across sample sites, habitats, and estuaries, including subsetting data to visualize patterns in specific metazoan groups and nematode families/genera. Bar plots of specific taxonomic groups were visualized using relative abundance, and differences among estuaries were tested separately for each group using Kruskal–Wallis tests, followed by pairwise Wilcoxon rank-sum tests with Benjamini–Hochberg correction for multiple comparisons.

Differential relative-abundance analyses were conducted with ALDEx2 (Fernandes et al., 2013, 2014) to identify ASVs associated with habitat restoration (San Dieguito) and pollution (Tijuana) relative to the other SONGS MMP estuaries using three main datasets (all-eukaryote, metazoan-only, and nematode-only). ALDEx2 analyses used raw count matrices from the merged biological sample dataset (which collapsed DNA extraction and technical PCR replicates). For comparisons of differential abundance in the all-eukaryote and metazoan-only ASV datasets, ASVs were retained when they had at least 10 reads across the dataset and occurred in at least three biological samples. For comparing differentially abundant nematode ASVs across estuaries, ASVs were retained when they had at least five total reads across the dataset and occurred in at least two biological samples, due to the smaller size of the nematode-only ASV dataset. ALDEx2 centered log-ratio transformations were generated with 128 Monte Carlo samples and the denominator set to all features. Unpaired Welch tests and ALDEx2 effect sizes were calculated, and significance was defined using the Benjamini–Hochberg-adjusted Welch-test *p*-value (we.eBH < 0.05). Positive effect sizes indicated greater relative abundance in the focal estuary, whereas negative effect sizes indicated greater relative abundance in the pooled comparison group. The strongest significant features from each direction were visualized together with estuary-level mean relative read abundances.

### Nematode Life History and Bioindicator Analyses

To examine the potential of meiofauna as bioindicator taxa, metabarcoding ASVs with taxonomy assignments to Nematoda were subsetted from the overall dataset. Nematode ecological traits were determined using ASV taxonomic assignments at the genus or family level. First, nematode ASVs were classified into feeding groups *sensu* Wieser (Wieser, 1953), using genus-level taxonomic assignments to categorize taxa as selective deposit feeders (1A), non-selective deposit feeders (1B), epistrate/epigrowth feeders (2A), or predators/omnivores (2B). An additional category was used to accommodate animal parasitic nematodes. ASVs lacking sufficient taxonomic resolution for a supported feeding-group assignment, and nematode genera that could not be classified into a clear feeding group based on the literature, were categorized as "unknown." Next, nematode ASVs were classified into three categorical bins (resilient, neutral, or sensitive) corresponding to the marine nematode bioindicator index developed by Ridall and Ingels (Ridall & Ingels, 2021), which synthesizes decades of ecological literature and summarizes genus-specific responses to environmental disturbance and pollution. Nematode genera not specifically listed in this index were classified as “unknown”. Finally, nematode ASVs were classified using the Maturity Index developed by Bongers (Bongers, 1990; Bongers et al., 1991), whereby genus/family assignments were used to assign a numerical score to each ASV corresponding to the colonizer-persister (c-p) scale. The c-p scale contains integers between one and five, where a numerical score of one corresponds to extreme colonizers (opportunistic nematode species known to exhibit rapid reproduction, high fecundity, short life cycles, and high tolerance to pollution, disturbance, or nutrient-enriched conditions) and a score of five corresponds to an extreme persister (nematode species known to exhibit slow reproduction, extended life cycles, low fecundity, and high sensitivity to physical and chemical disturbances). Nematode taxa without enough published information to assign a definitive c-p score were classified as “unknown”.

Our analysis did not calculate a traditional Maturity Index, as we relied on the more recent MarNemaFunDiv classification (Daché et al., 2025), which adapts the classical maturity index for marine nematode families/genera and combines c–p2 and c–p3 into a single category. We calculated a read-weighted c–p score for each sediment core using numerical scores of 1 for c–p1, a score of 2.5 for c–p2–3, a score of 4 for c–p4, and a score of 5 for c–p5. The score was calculated as the abundance-weighted mean among classified nematode reads only; taxa with unknown c–p assignments were excluded from the score. Differences in sample-level read-weighted c–p scores among estuaries were evaluated using a Kruskal–Wallis test followed by pairwise Wilcoxon rank-sum tests with Benjamini–Hochberg adjustment. Coverage of c–p scores was quantified independently for sequence reads and ASVs. For each biological sample, the percentage of nematode reads with a supported c–p assignment was calculated relative to total nematode reads, and the percentage of classified ASVs was calculated relative to the total number of nematode ASVs detected. Sample-level coverage values were then summarized by estuary to evaluate differences in the taxonomic representation underlying the life-history analyses.

To complement ecological community analyses and nematode life history indexes, selected nematode genera with literature-supported bioindicator relevance and distinct spatial patterns in our SONG MMP benthic eDNA dataset were further summarized by estuary. A subset of nematode genera with potential use as estuary bioindicators were selected for visualization: *Daptonema*, *Terschellingia*, *Sabatieria, Tripyloides,* and *Halalaimus*. Relative read abundance for each selected genus was calculated within the nematode assemblage and visualized by estuary.

## Results

### Sequencing depth and benthic community assemblages

Our sequencing runs generated 92,950,761 raw reads across 1,331 metabarcoding libraries, comprising 1,296 benthic eDNA libraries (inclusive of biological, DNA extraction, and technical PCR replicates) and 35 controls (15 DNA extraction blanks, 10 PCR negative controls, and 10 PCR positive controls; **Table S2**). After DADA2 quality filtering, decontamination, and removal of non-target ASVs and control samples, our final dataset contained 43,610,888 sequencing reads and 58,099 eukaryotic ASVs. A principal component analysis of sediment environmental variables was generated across estuarine samples used for sediment core analyses to assess environmental similarity across sites (**Figure S1**). The sediment core PCA showed that sediment cores mostly grouped by estuary, with substantial overlap between sediment cores from Mugu and Carpinteria, while San Dieguito and Tijuana sediment properties were more spread out (particularly the tidal creek samples in these latter two sites; **Figure S1**). An nMDS ordination was also constructed prior to removal of contaminant ASVs, confirming that biological samples grouped strongly by estuary and showed minimal overlap with control samples (**Figure S2**).

Metabarcoding libraries from the same sample site (all biological and technical replicates) generally clustered strongly together in nMDS ordinations (**Figure S3**), with a few exceptions. Metazoa accounted for 6,155 ASVs (10.6% of all retained ASVs) and 19,946,123 reads (45.7% of the final dataset), and Nematoda accounted for 2,463 ASVs (4.2% of all retained ASVs) and 5,850,337 reads (13.4% of the final sequence reads), respectively. Final sequencing depth ranged from 2,397 to 1,961,745 reads per biological sample (per 50 ml Falcon tube sediment core), with a median of 280,374 reads per sample. Per-sample ASV richness ranged from 81 to 2,513 ASVs, with a median of 1,071 ASVs (**Table S2**). Most benthic eukaryote ASVs were unique to each estuary (**Figure S4**), although a small subset of ASVs were shared between all four SONGS MMP estuaries. These patterns of unique/shared ASVs were consistent across all three 18S datasets (all eukaryotes, metazoa, and nematodes).

### Estuary identity is the strongest factor structuring benthic communities

Ecological analyses revealed that the four SONGS MMP estuaries had distinct benthic eDNA signatures, and estuary identity was the primary factor driving benthic community assemblages. The nMDS ordination showed pronounced estuary-associated structure, with biological samples from the same estuary generally occupying similar regions of ordination space (**Figure 2A**; 2D stress = 0.183). Pairwise PERMANOVA distinguished all estuary pairs after Benjamini–Hochberg correction (*p* = 0.001 for all comparisons; **Table S3**). The smallest pairwise effect occurred between Carpinteria and Mugu (R² = 0.116; F = 9.14), indicating comparatively greater similarity between their respective benthic communities, as further evidenced by overlapping points in beta diversity analyses (pink and green circles, **Figure 2**). The remaining pairwise effect sizes ranged from R² = 0.191 for Carpinteria versus San Dieguito to R² = 0.215 for Carpinteria versus Tijuana. Notably, benthic assemblages at Tijuana and San Dieguito formed distinct and isolated sample groupings in nMDS ordinations (**Figure 2**), with each estuary clustering strongly and separately from the other two SONGS MMP estuaries (yellow and blue circles, **Figure 2**).

**Figure 2:**
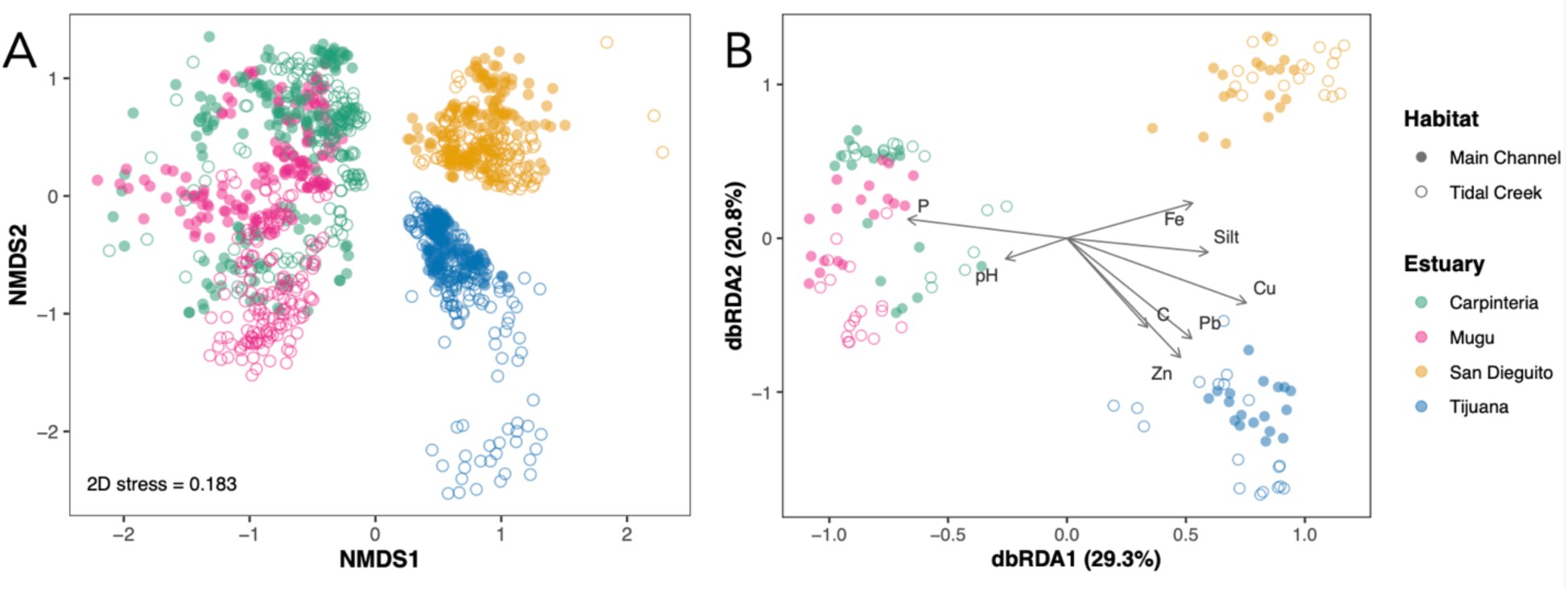
Estuary-specific eDNA signatures in benthic microeukaryote communities. **A)** Non-metric multidimensional scaling (nMDS) ordination of Hellinger-transformed ASV abundances based on Bray–Curtis dissimilarities, with 2D stress value shown on plot. Points depict all metabarcoding libraries generated in this study (3x biological replicate sediment cores at each site, 3x DNA extraction replicates per core, and 3x PCR technical replicates per DNA extraction; total 1296 libraries) depicted by estuary (color) and habitat (shape). PERMANOVA detected significant effects of estuary, habitat, and estuary × habitat interaction, with estuary explaining the largest proportion of eDNA benthic community variation (**Table S3**). **B)** Distance-based redundancy analysis (dbRDA) showing the relationship between benthic eDNA community composition and sediment environmental variables, with points representing merged biological replicates. Vectors represent selected significant environmental predictors retained for visualization, with arrow direction and length indicating the direction and relative strength of association with community variation. Axis labels indicate the percentage of constrained variation explained by each dbRDA axis.

Benthic eDNA community composition was strongly associated with sediment environmental conditions in SONGS MMP estuaries (dbRDA; **Figure 2B**; **Table S4**). The forward-selected environmental model retained 16 sediment predictors (out of 23 variables) and explained 37.0% of total community variation, with an adjusted explained proportion of 29.1%. The overall model was significant (F = 4.66; *p* = 0.001). The first two constrained axes collectively represented 50.1% of the environmentally constrained variation, with dbRDA1 accounting for 29.3% and dbRDA2 for 20.8%. Thus, the pronounced spatial turnover among estuaries corresponded with multivariate gradients in sediment chemistry and composition. Because sediment conditions also differed among estuaries, a partial dbRDA was used to evaluate environmental associations after accounting for estuary identity. Environmental predictors remained significantly associated with community composition after estuary identity was conditioned out (F = 2.57; *p* = 0.001). Within the estuary-controlled model, phosphorus produced the largest sequential contribution (F = 5.92; *p* = 0.001), followed by chromium (F = 3.97; *p* = 0.001), cadmium (F = 3.70; *p* = 0.001), copper (F = 3.51; *p* = 0.001), and TOC (F = 3.37; *p* = 0.001). Community composition was also significantly associated with zinc, silt content, pH, lead, manganese, calcium, base saturation, iron, nickel, and total nitrogen. Magnesium was the only retained predictor that was not significant after accounting for estuary (F = 1.24; *p* = 0.064). Environmental factors that correlated with the separation of Mugu and Carpinteria benthic assemblages included higher Phosphorus concentration in Carpinteria and higher sediment pH in Mugu, while San Dieguito communities were driven by higher levels of Iron and Silt in estuary sediments (**Figure 2B**). Tijuana benthic assemblages were driven by extremely high TOC (exhibiting the highest mean sediment carbon out of all four estuaries) and heavy metal concentrations (Zinc, Lead, and Copper), indicating high levels of pollution across all locations within Tijuana (**Figure 2B**). Despite Tijuana being a “reference” estuary, these results indicated that we should hereon consider Tijuana as a second disturbed wetland within the SONGS MMP that is subjected to ongoing anthropogenic impacts similar to San Dieguito. Collectively, these beta-diversity and environmental analyses results indicate that benthic eDNA community turnover reflected both broad environmental differentiation among estuaries as well as finer-scale sediment properties within each site.

### Restored estuarine habitats in San Dieguito exhibit the highest alpha-diversity

Overall, estuary identity was the principal factor affecting local alpha diversity (**Figure 3, Table S5**). Surprisingly, San Dieguito displayed the highest mean Shannon diversity (3.94) and evenness (0.698), whereas Mugu had the lowest values for both metrics (Shannon = 2.94; evenness = 0.548). Shannon diversity was significantly lower in Mugu than in Carpinteria (*p* = 0.017) and San Dieguito (*p* = 0.002), and significantly higher in San Dieguito than in Tijuana (*p* = 0.023). Evenness was also significantly lower in Mugu than in Carpinteria (*p* = 0.011) and San Dieguito (*p* = 0.002). The remaining pairwise comparisons were not significant after correction for multiple testing. Counterintuitively, these results indicate that habitat restoration at San Dieguito Lagoon has led to increased benthic biodiversity that is higher than all other SONGS MMP estuaries, and this high alpha diversity is significant and consistent across multiple metrics (ASV richness, Shannon Diversity, Inverse Simpson Diversity, and Evenness; **Figure 3**).

**Figure 3:**
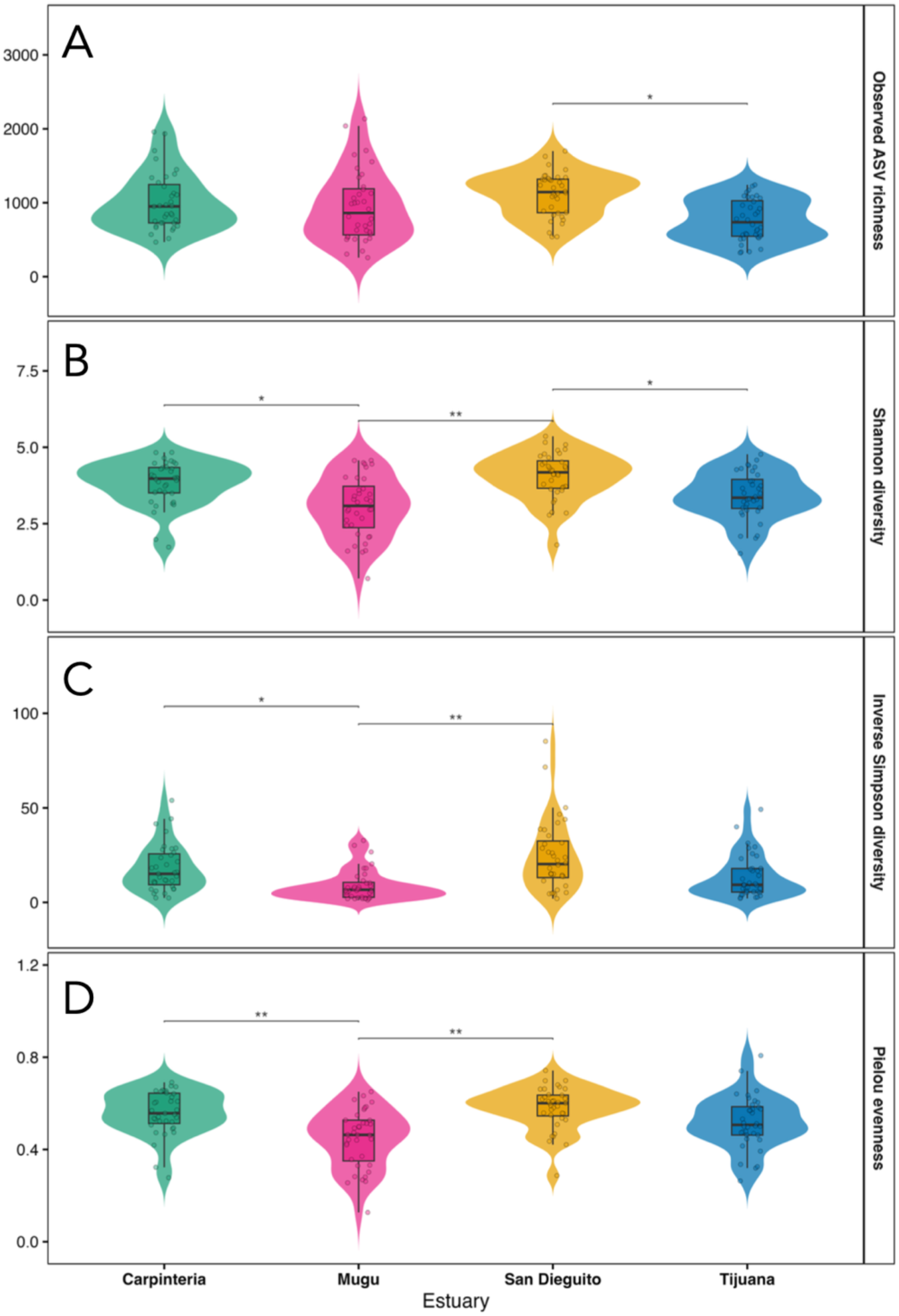
Habitat restoration in San Dieguito Lagoon increases benthic alpha diversity. Four alpha diversity metrics calculated for benthic microeukaryote assemblages across four estuaries in the SONGS MMP: Observed ASV richness (A), Shannon Diversity (B), Inverse Simpson Diversity (C), and Pielou Evenness (D). Points represent biological samples, boxes show medians, and violins show the distribution of values. Asterisks mark significant pairwise contrasts following aligned rank transform models and Benjamini–Hochberg correction: *p* < 0.05 (single asterisk) and p < 0.01 (double asterisk).

Habitat (main channel vs. tidal creeks) did not exert a consistent effect across estuaries, although its influence on observed richness was statistically significant within Mugu Lagoon (**Figure 4)**. Habitat effects were also detected within each estuary, although their magnitude varied substantially. PERMANOVA analysis showed that the differences between Main Channel and Tidal Creek communities were strongest in Mugu (R² = 0.188; F = 7.85; *p* = 0.001) and San Dieguito (R² = 0.143; F = 5.65; *p* = 0.001) (**Table S3**). Habitat explained a smaller proportion of within-estuary variation in Carpinteria (R² = 0.065; F = 2.38; *p* = 0.003) and Tijuana (R² = 0.074; F = 2.71; *p* = 0.001).

**Figure 4:**
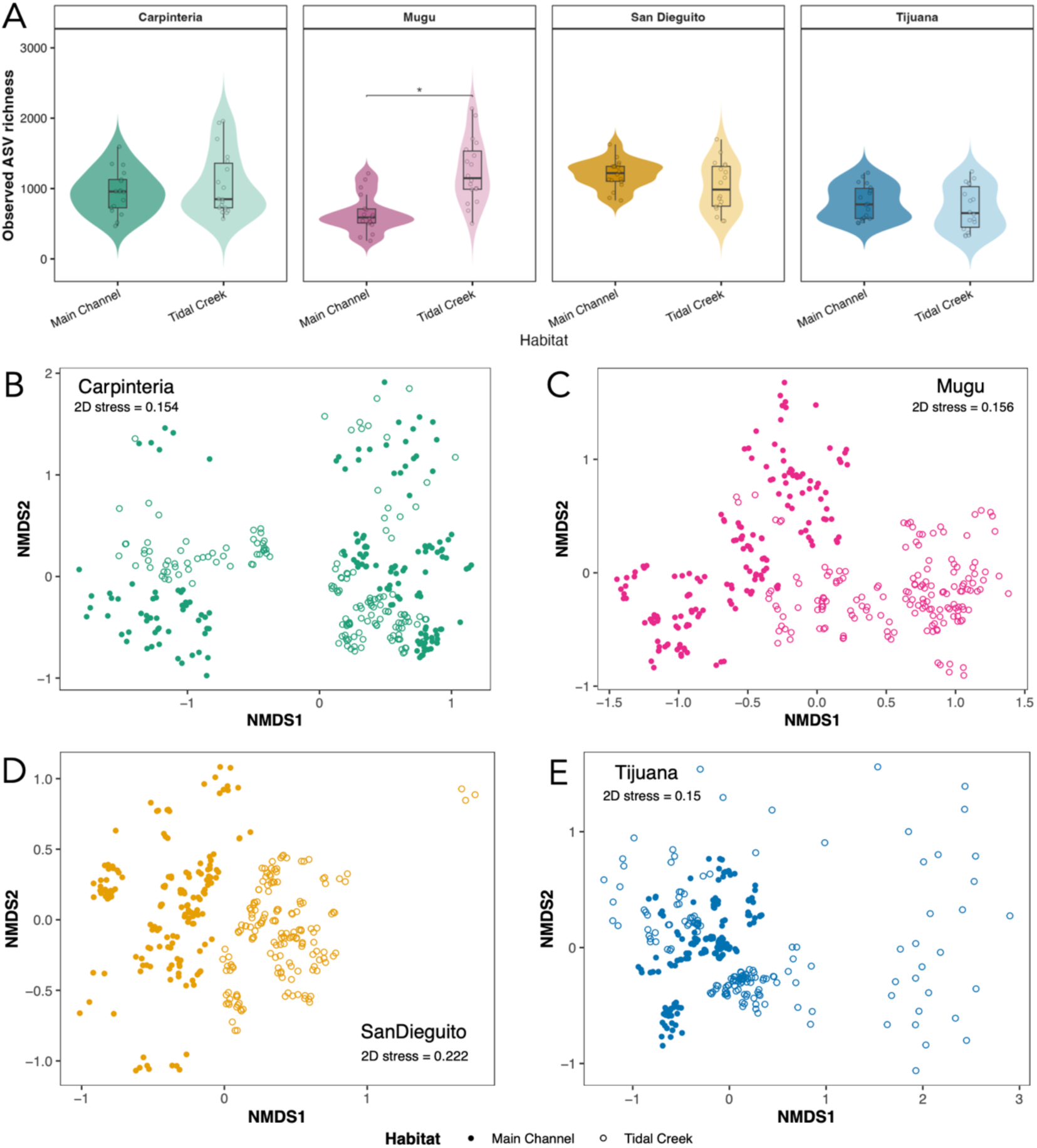
The influence of tidal creek and main channel microhabitats varies by estuary. **A)** Violin plots showing observed ASV richness calculated from the merged, contaminant-filtered ASV table and grouped by habitat within each estuary (main channel versus tidal creek samples). Points represent biological samples, boxes show medians, and violins show the distribution of values. Asterisks mark significant pairwise contrasts following aligned rank transform models and Benjamini–Hochberg correction (*p* < 0.05). Aligned rank transform models did not detect a significant overall habitat effect on observed ASV richness, but a significant estuary × habitat interaction indicated that habitat-associated richness patterns varied among estuaries. Mugu was the only estuary with a significant difference between habitats, with greater observed richness in Tidal Creek than Main Channel samples. **B-E)** Non-metric multidimensional scaling (nMDS) ordinations of Hellinger-transformed ASV abundances based on Bray–Curtis dissimilarities, with 2D stress value shown on plot. Grouping of benthic eDNA communities for all replicate samples across main channel (solid circles) and tidal creek (open circles) habitats within Carpinteria Salt Marsh (B), Mugu Lagoon (C), San Dieguito Lagoon (D), and Tijuana Estuary (E).

Observed ASV richness was assessed separately as a sequencing-depth sensitivity analysis (**Figure S5**; **Table S5**). ASV richness differed among estuaries (F = 3.54; *p* = 0.023), and the estuary-by-habitat interaction was significant (F = 4.19; *p* = 0.034), indicating that habitat-associated richness patterns varied among estuaries. The only significant within-estuary habitat contrast occurred in Mugu, where Tidal Creek samples displayed greater observed richness than Main Channel samples (*p* = 0.046).

### Convergent benthic eDNA signatures of estuary restoration and pollution

The relative contribution of major metazoan groups differed significantly among estuaries for Nematoda, Polychaeta, and the remaining Metazoa (Kruskal–Wallis tests; p < 0.001 for all groups; **Figure 5A,5B**). Nematodes contributed the greatest mean proportion of metazoan reads in Mugu (48.3%), followed by Carpinteria (28.7%), Tijuana (23.1%), and San Dieguito (8.3%). Nematode relative read abundance was significantly lower in San Dieguito than in other estuaries (p < 0.001 for all comparisons). Mugu also supported a greater nematode contribution than Carpinteria (p = 0.020) and Tijuana (p = 0.002), whereas Carpinteria and Tijuana did not differ significantly. Polychaetes showed a different spatial pattern (**Figure 5A**), contributing the greatest mean proportions of metazoan reads in Carpinteria (44.0%) and Mugu (41.2%), compared with Tijuana (15.2%) and San Dieguito (11.7%). Carpinteria and Mugu did not differ significantly from one another, nor did San Dieguito and Tijuana. In contrast, both Carpinteria and Mugu supported significantly greater polychaete relative read abundance than San Dieguito and Tijuana (all adjusted p <= 0.004). San Dieguito and Tijuana were overall characterized by dominance of other metazoan taxa (non-nematode and non-polychaete ASVs), accounting for mean proportions of 80.0% and 61.8% of metazoan reads, respectively, compared with 27.3% in Carpinteria and 10.6% in Mugu (**Figure 5A**). All pairwise comparisons for this category were significant after multiple-testing correction (p < 0.001). Despite San Dieguito and Tijuana representing two different categories of disturbance (habitat restoration and pollution, respectively), both estuaries exhibited high relative abundance of crustaceans and gastrotrichs (order Chaeotonotida; **Figure 5B**). In contrast, nematodes and polychaetes dominated benthic metazoan communities at Mugu and Carpinteria (**Figure 5B**), and nematode taxonomic assemblages (**Figure 5C**) and feeding groups (**Figure S6**) were also more variable across sampling sites within Mugu and Carpinteria, suggesting a higher degree of spatial variation within these two SONGS MMP sites. Uniquely amongst all estuaries, Tijuana also exhibited a visibly high relative abundance of Mediophyceae in the overall benthic eukaryotic assemblage (**Figure S7**), and this diatom family was recovered as a statistically significant bioindicator in both Tijuana and San Dieguito (ALDEx2 analyses, described below).

**Figure 5:**
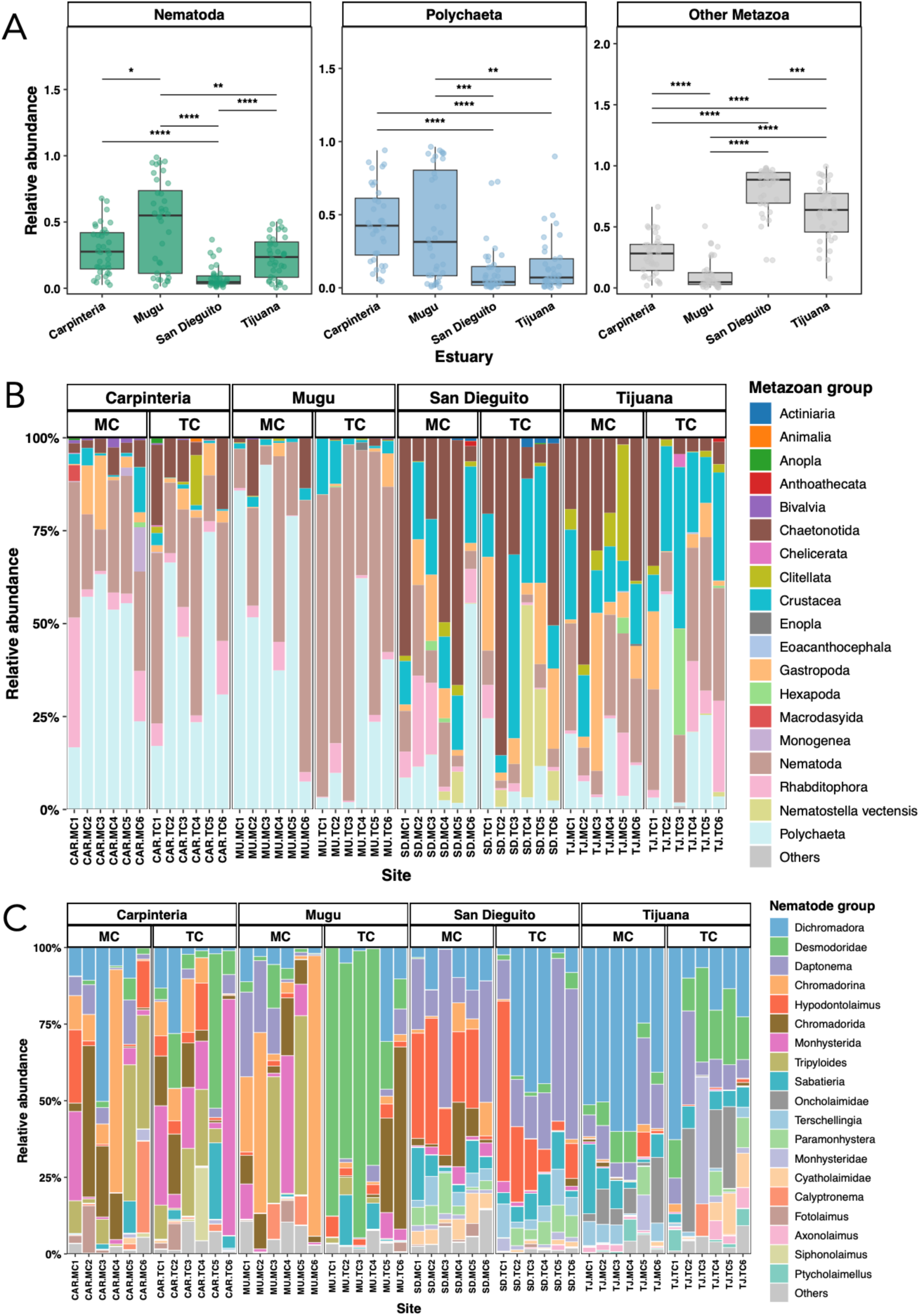
Convergent benthic eDNA signatures of habitat restoration and pollution. **A)** Relative abundance of Nematoda, Polychaeta, and other Metazoa across estuaries, calculated from the merged, contaminant-filtered ASV table subset for metazoan phyla. Boxplots show medians, with points representing individual merged biological samples. Asterisks indicate significant pairwise differences among estuaries. **B-C)** Taxonomy bar charts showing relative abundance of 18S rRNA ASVs with taxonomic assignments to major metazoan groups (B) and major nematode families and genera (C) recovered across tidal creek and main channel sampling sites in the four SONGS MMP estuaries. Restored (San Dieguito) and polluted (Tijuana) estuaries are both characterized by lower relative abundance of nematodes and polychaetes and higher abundance of other metazoa (particularly Crustacea and Chaetonotida gastrotrichs).

Differences in nematode taxonomic composition were accompanied by distinct signatures in the nematode bioindicator index as well as contrasting colonizer–persister (c-p) life histories of nematode genera (**Figure 6**). San Dieguito and Tijuana both diverged strongly from benthic eDNA signatures in Carpinteria and Mugu. Categorical classifications of nematode taxa (**Figure 6A**) indicated that Tijuana was dominated by disturbance-resilient nematode genera, while San Dieguito was unlike all other estuaries and showed the largest proportions of neutral and sensitive nematode taxa. Numerical classifications using the nematode maturity index c-p scores (**Figure 6B)** further emphasized the dominance of disturbance-tolerant nematodes at Tijuana and the persistence of comparatively sensitive nematode taxa at San Dieguito. Read-weighted c–p distributions varied among estuaries, with Tijuana displaying the lowest mean c-p value (i.e., more colonizers) and San Dieguito having the highest mean c-p value (i.e., more persisters). Carpinteria and Mugu occupied intermediate positions and showed broader distributions across the c–p gradient. Across sites, intermediate/stress-associated taxa (i.e., c–p values of 2–3) comprised the dominant classified life-history category, whereas c–p 4 taxa contributed more strongly to several San Dieguito samples. Extreme colonizers (c–p 1) and extreme persisters (c–p 5) represented comparatively small fractions of the nematode assemblage. Notably, the proportion of nematode reads lacking a c–p assignment varied substantially among estuaries (**Figure 6B and S8**), from 12% in San Dieguito to 32% in Tijuana, 39% in Carpinteria, and 51% in Mugu, reflecting differences in taxonomic resolution available for nematode life-history classification. Failure to assign a c-p score for many nematode ASVs in our SONGS MMP dataset reflected either a lack of reference DNA barcodes (whereby many nematode ASVs could not be assigned below family or order level) or insufficient scientific literature about the life history of specific nematode genera.

**Figure 6:**
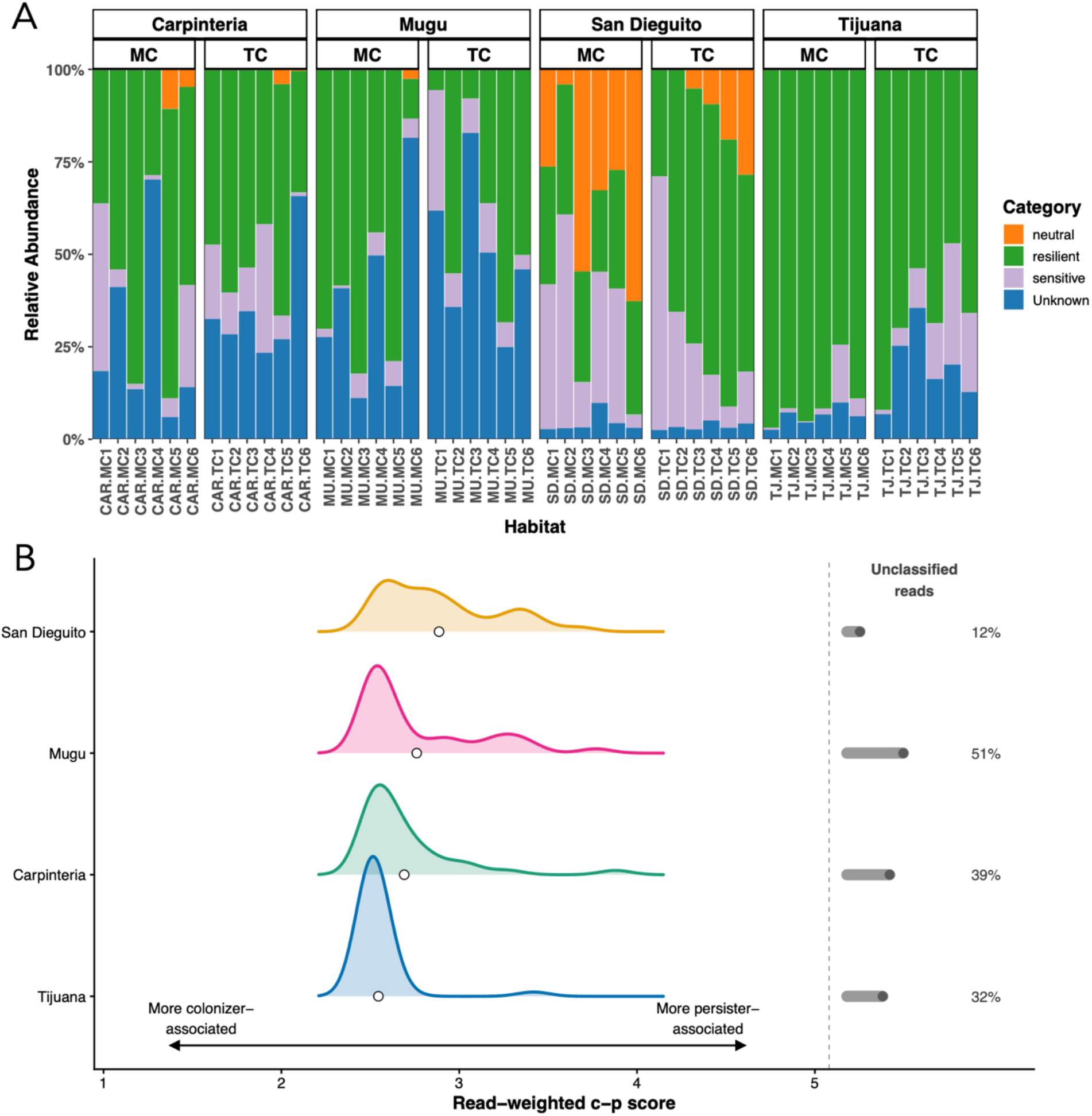
Habitat restoration in San Dieguito results in atypical benthic communities. Nematode taxa in restored San Dieguito habitats are dissimilar from all other estuaries in terms of life history strategies and resilience to disturbance. **A)** Classification of estuarine nematode ASVs according to the bioindicator index developed by Ridall and Ingels (2021), where genus-level ASV assignments were classified as resilient, neutral, or sensitive to environmental perturbations based on a synthesis of meiofauna literature. **B)** Distribution of Maturity Index scores for all nematode ASVs recovered from SONGS MMP estuaries that could be reliably assigned a numerical c-p value. Sample-level read-weighted colonizer–persister (c–p) scores were calculated for each estuary. White circles indicate mean c–p scores, with lower values representing more colonizer-associated assemblages and higher values representing more persister-associated assemblages. Gray indicators at right of the plot show the proportion of nematode reads lacking a c–p assignment in each estuary, due to insufficient information available for some marine nematode genera.

Together, these results showed that SONGS MMP estuaries differed not only in the relative contribution of nematodes to the broader metazoan assemblage, but also in the taxonomic and life-history composition of the nematode communities. San Dieguito supported the lowest overall nematode contribution to metazoan reads yet, counterintuitively, exhibited a nematode assemblage shifted toward higher numerical c–p values and relatively high proportions of neutral and sensitive nematode genera. Conversely, Mugu supported the greatest nematode contribution but showed distinct taxonomic profiles and average c-p scores that were lower than restored habitats at San Dieguito. Tijuana showed a consistent signal of nematode communities that would be highly tolerant to heavy metal pollution at this site, as evidenced by dominance of resilient nematode bioindicators and the lowest overall c-p scores indicative of highly opportunistic and rapidly reproducing nematode species.

### Specific microeukayote bioindicators distinguish restored habitats versus polluted estuaries

Although San Dieguito and Tijuana displayed convergence in benthic eDNA signatures (severe reductions of nematodes and polychaetes; **Figure 5A)**, differential abundance analysis of benthic ASVs using ALDEx2 also revealed a unique set of bioindicator taxa within each estuary. Differential relative abundance analysis identified 390 ASVs that distinguished San Dieguito from the other SONGS MMP estuaries after correction for multiple comparisons (ALDEx2; **Figure 7A**, **Table S6**). Of these, 258 ASVs were significantly more abundant in San Dieguito, whereas 132 were significantly more abundant in the remaining estuaries. Diatom ASVs represented nearly half of the San Dieguito bioindicator ASVs, accounting for 123 of the 258 ASVs (47.7%) with greater relative abundance in this restored estuary. By comparison, only 34 of the 132 ASVs (25.8%) with enriched abundances in the other estuaries had taxonomic assignments to diatoms. The nine diatom ASVs with the largest positive effect sizes in San Dieguito had taxonomic assignments to *Navicula veneta, Amphora coffeiformis, Cylindrotheca closterium*, *Nitzschia,* Mediophyceae, and Bacillariophyceae (four ASVs). Effect sizes for these diatom ASVs ranged from 2.12 to 3.14, and all remained significant after Benjamini–Hochberg correction (p < 0.001). The three remaining bioindicator ASVs enriched in San Dieguito had taxonomic assignments to Labyrinthulomycetes and nematodes (*Paramonhystera albigensis* and *Daptonema* sp.).

**Figure 7:**
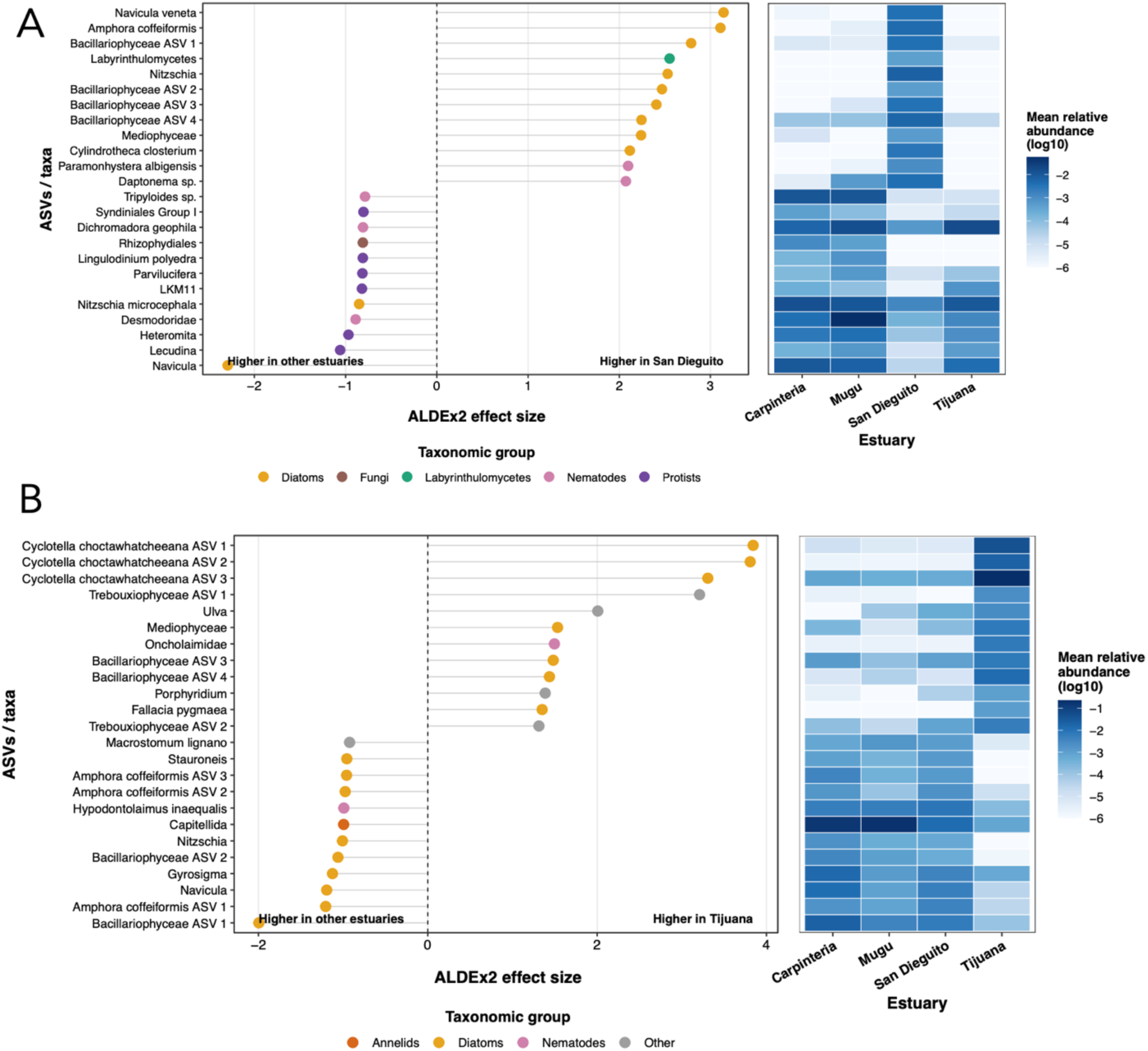
Microeukaryote bioindicator ASVs of habitat restoration and pollution. Differentially abundant ASVs identified as bioindicators of estuary restoration in San Dieguito Lagoon (**A**) and polluted habitats in Tijuana Estuary (**B**). Microeukaryote taxa represent the ASVs with the strongest ALDEx2 effect sizes identified for the selected estuary versus the remaining SONGS MMP sites, with positive ALDEx2 values indicating greater relative abundance in the selected estuary and negative values indicate greater relative abundance in the other estuaries. Points are colored by broad taxonomic affiliation. The heatmap shows mean relative read abundance on a Log_10_ scale. All displayed ASVs were significant after Benjamini–Hochberg correction (p <0.05).

Tijuana also exhibited a distinct signature of differentially abundant ASVs in ALDEx2 analyses, with 182 ASVs statistically enriched in Tijuana and 121 other ASVs found to be more abundant in the remaining pooled estuaries (**Figure 7B**; **Table S6**). Similarly to San Dieguito, diatoms accounted for nearly half of the ASVs that were statistically enriched in Tijuana (45.1% of ALDEx2-identified ASVs, with 82 of 182 Tijuana ASVs with taxonomic assignments to diatoms). The three most differentially abundant ASVs in Tijuana were assigned to the diatom species *Cyclotella choctawhatcheeana* (effect sizes ranging from 3.31 to 3.84), with *Fallacia pygmaea* representing another differentially abundant diatom ASV unique to Tijuana. Other ALDEx2 bioindicators of polluted habitats in Tijuana were assigned to Oncholaimidae nematodes and three algal ASVs (*Ulva* sp. sea lettuce, *Porphyridium* red algae, and Trebouxiophyceae green algae; **Figure 7B**).

A subset of bioindicators identified by ALDEx2 also appeared to converge across both San Dieguito and Tijuana. Diatom ASVs assigned to Mediophyceae and Bacillariophyceae (**Figure 7**), crustacean ASVs assigned to Podocopida (an order of ostracods; **Figure S9**) as well as nematode ASVs assigned to *Terschellingia longicaudata* and the nematode genera *Daptonema* and *Sabatieria*, all showed statistically higher abundances in both restored and polluted estuaries (**Figures 7, S9, S10**). Similarly, another subset of ASVs appeared to represent sensitive bioindicators that became statistically less abundant, and in some cases almost disappeared entirely, from San Dieguito and Tijuana. The strongest negative effect was observed for a *Navicula* diatom ASV (effect size greater than -2 in ALDEx2 analyses of the entire microeukaryote dataset; **Figure 7**), and other sensitive bioindicators included the nematode genus *Tripyloides* and certain lineages within the nematode family Desmodoridae and order Monhysterida (**Figure S10**). Generally, ASVs that were statistically depleted in San Dieguito and Tijuana represented a broader mix of nematodes, protists, fungi, and diatoms (**Table S6**). Notably, different polychaete ASVs with assignments to order Capitellida were statistically enriched and depleted in San Dieguito and Tijuana (often with one Capitellida bioindicator ASV being enriched in one estuary and depleted in the other; **Figure S9**), suggesting lineage-specific responses to physical disturbance or pollution.

Finally, we observed that literature-supported nematode bioindicator taxa (identified by (Ridall & Ingels, 2021) were consistently recovered as benthic eDNA ASVs that were statistically significant in ALDEx2 differential abundance analyses (**Figures 7, S9, S10**), suggesting that relative abundances of specific nematode ASVs provide a reliable measure of both physical disturbance and pollution in estuarine habitats (**Figure 8**). The tolerant genus *Daptonema* was most abundant in San Dieguito, where it represented approximately 25% of nematode reads, compared with 12% in Tijuana, 7.2% in Mugu, and 4.3% in Carpinteria. Similarly, *Terschellingia*, also a tolerant genus, showed greater abundance in San Dieguito and Tijuana but was rare in Carpinteria and nearly absent in Mugu. *Sabatieria* occurred across all four estuaries but was most abundant in San Dieguito and Tijuana. Overall, the sensitive genus *Halalaimus* occurred at low abundances but was more commonly found in Carpinteria and Mugu than in San Dieguito or Tijuana. In certain cases, however, previous meiofauna studies conflict with findings from the present eDNA assessment of SONGS MMP estuaries. The nematode genus *Tripyloides* is typically considered tolerant to environmental disturbance (Ridall & Ingels, 2021), however ASVs with taxonomic assignments to *Tripyloides* showed the opposite trend in the present dataset (**Figure 8**), contributing approximately 14% and 9.2% of nematode reads in Carpinteria and Mugu, respectively, while remaining nearly absent from San Dieguito and Tijuana. Similar to Capitellida polychaete ASVs, this suggests that we continue to lack data for many benthic invertebrate groups containing novel biodiversity or lineage-specific responses to different kinds of environmental perturbations.

**Figure 8:**
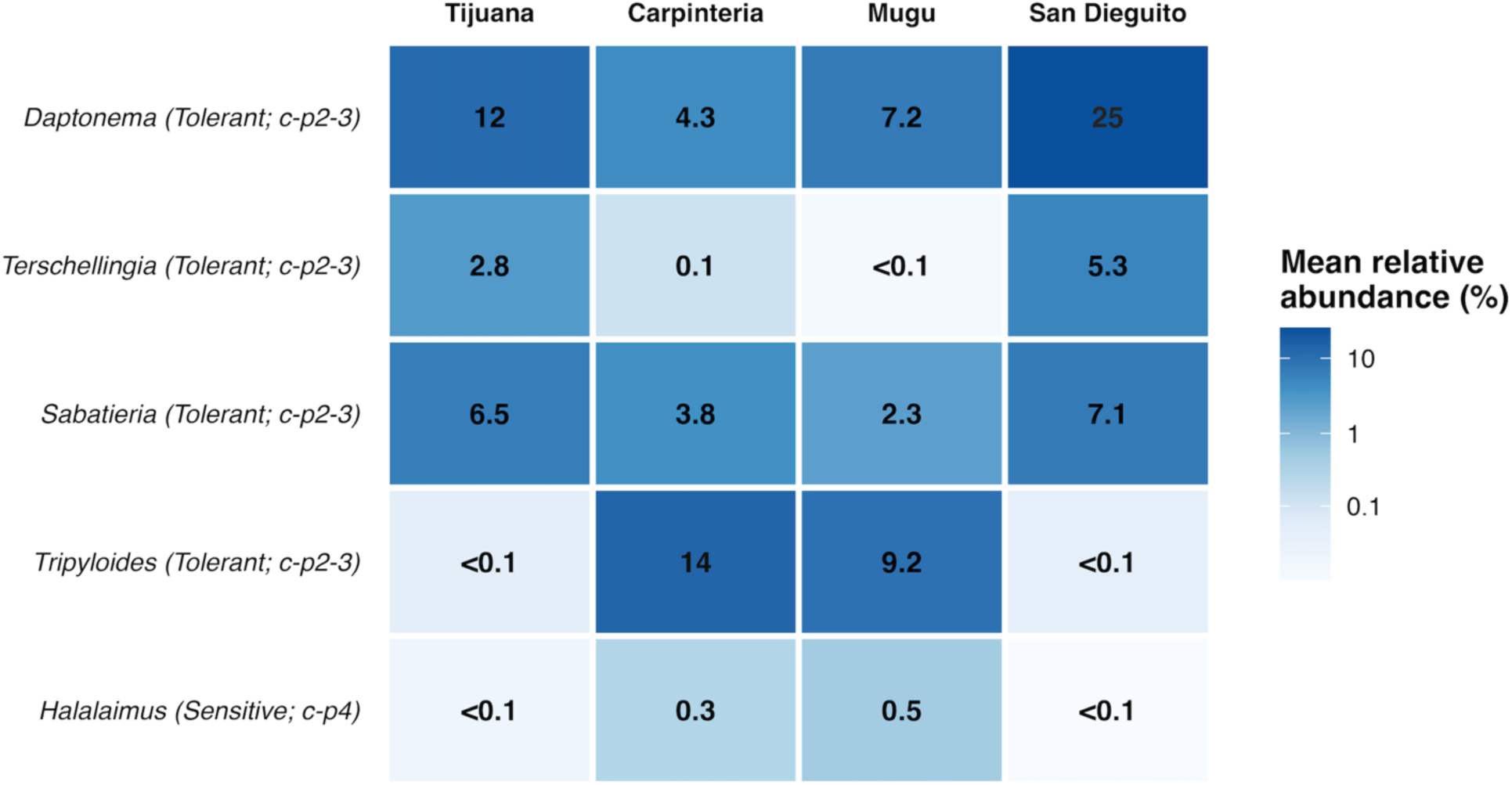
Nematode bioindicators of estuary restoration and pollution. Mean relative abundance of selected literature-supported bioindicator nematode genera: *Daptonema*, *Terschellingia*, *Sabatieria*, *Halalaimus*, and *Tripyloides*. Cell values represent mean relative abundance (%) within each estuary; shading is displayed on a log-scaled abundance gradient to allow visualization of both high- and low-abundant taxa.

## Discussion

Our study confirms that benthic eDNA is a powerful tool for evaluating estuarine biodiversity and assessing overall ecosystem health. By generating a large-scale 18S rRNA metabarcoding dataset that included extensive biological and technical replication, we were able to confirm our first hypothesis. Benthic microeukaryote assemblages in San Dieguito Lagoon exhibited consistent eDNA signatures of ongoing habitat restoration. These signals were apparent in alpha-diversity analyses, site-specific clustering in beta-diversity ordinations, and benthic community patterns indicative of habitat restoration both at higher taxonomic levels and the level of individual bioindicator ASVs. Surprisingly, San Dieguito exhibited the highest biodiversity out of all four SONGS MMP estuaries in Southern California, a finding that is consistent with previous estuarine eDNA studies in Australia (Chariton et al., 2010, 2015; Dafforn et al., 2013). In southeast Queensland, biotic richness was 25-35% greater in the most disturbed estuary (out of five sampled), which the authors attributed to large inputs of terrestrial material from agricultural runoff and catchment activities (Chariton et al., 2015). Similarly, polychaete richness and abundance has been observed to increase in estuaries subjected to severe metal contamination and simultaneous organic enrichment, where biota respond favorably to increased nutrient availability in spite of the pollution (Dafforn et al., 2013). These patterns suggest that habitat restoration at San Dieguito may adhere to the intermediate disturbance hypotheses (Osman, 2015), where sufficient resources exist within this estuary to facilitate the coexistence of a larger number of benthic species, and disturbance pressures are not extreme enough to reduce overall biodiversity or allow for dominance of certain species. This is further supported by nematode bioindicator categories and numerical maturity index scores (**Figure 6**) that confirm high proportions of sensitive nematode genera in San Dieguito that would typically be adversely impacted by high levels of habitat disturbance. However, previous studies have cautioned against the use of alpha diversity metrics as they are not a reliable indicator of ecological conditions in estuaries (Chariton et al., 2015) and such metrics are more heavily impacted by PCR errors and molecular protocols (Anmarkrud et al., 2025; Shirazi et al., 2021). Furthermore, our exploration of more detailed analyses suggested that San Dieguito hosts benthic communities that are not typical of natural tidal wetlands.

Some of the most striking findings in the present study are the convergent benthic bioindicators of restored and polluted estuaries, whereby San Dieguito and Tijuana show a surprising number of community similarities inferred from eDNA data. First, nematodes and polychaetes showed significantly reduced relative abundances at both sites (**Figure 5A**), in stark contrast to Mugu and Carpinteria reference estuaries where these two metazoan groups proportionally dominated the benthic assemblages. San Dieguito and Tijuana instead showed significantly higher relative abundances of other metazoan groups, namely crustaceans and gastrotrichs which were consistently recovered in high proportions across most sample sites in these impacted estuaries (**Figure 5B**). ALDEx2 analyses identified specific bioindicator ASVs within these two enriched metazoan groups such as Podocopida (an order of ostracods) and gastrotrichs within the order Chaeotonotida (**Figure S9**). Benthic ASVs assigned to two diatom families (Mediophyceae and Bacillariophyceae) and three nematode genera (*Terschellingia*, *Daptonema*, and *Sabatieria*) were also recovered as consistent bioindicator taxa that were statistically enriched in benthic eDNA assemblages across both San Dieguito and Tijuana (**Figures 7 and S10**). The utility of these specific taxa as bioindicators of disturbance is well supported by the literature. One previous eDNA study identified significant increases in Chaetonotida (gastrotrichs) during recovery of lake ecosystems following major pesticide inputs (Eastwood et al., 2023), and different gastrotrich lineages are known to be more or less tolerant to anthropogenic disturbance (Hummon et al., 1990; Todaro et al., 2019). Ostracods are also known as sensitive indicators of environmental change, and increasingly used as bioindicator taxa for both modern and historical pollution events (Tan et al., 2021; Yasuhara et al., 2012). Similarly, functional indexes have been developed for benthic diatoms in the family Bacillariophyceae to evaluate water quality and nutrient levels in a variety of marine ecosystems (Desrosiers et al., 2013), and the use of specific Bacillariophyceae eDNA ASVs for freshwater biomonitoring has advanced rapidly in recent years (Kahlert, 2026). A meta-analysis of nematode bioindicators identified *Sabatieria*, *Daptonema*, and *Terschellingia* as the top three tolerant genera (in that order; (Ridall & Ingels, 2021), with these three nematode taxa often thriving in marine sediments subjected to oil spills, heavy metal pollution, organic matter enrichment, and human-modified environments such as harbors and mariculture facilities. These nematode genera, along with other microeukaryote bioindicators recovered in this study (gastrotrichs, ostracods, and diatoms within the family Bacillariophyceae) have been consistently recovered as statistically significant eDNA bioindicators in estuaries worldwide (Chariton et al., 2010, 2015), further supporting the utility of these taxa for predicting poor ecosystem health in Southern California estuaries.

In contrast, the present eDNA dataset does not support our second hypothesis. We found that estuarine microhabitats played a variable role in spatially structuring benthic microeukaryote assemblages, and the location of sampling (main channel versus tidal creek sediments) was largely irrelevant to our assessment of ecosystem health since the overall community eDNA signals, as well as signals from specific bioindicator ASVs, were consistent within each estuary. We found that estuary identity was the strongest factor shaping benthic microeukaryote assemblages, a finding consistent with other estuary studies worldwide where both water and sediment eDNA cluster primarily by geographic location (Bracewell et al., 2026; Fais et al., 2020; Pansu et al., 2025; Singer et al., 2023; Suzzi et al., 2023). Given the constrained water outflow in tidal wetlands, and the assumed limited dispersal of many benthic microeukaryote taxa that lack dispersive propagule or larval stages (Martínez et al., 2025; Schratzberger & Ingels, 2017), these eDNA signals suggest biogeographic structuring of estuarine ecosystems. Recent studies have also revealed larger ecological trends in estuaries such as latitudinal gradients in species richness (Bracewell et al., 2026). In our Southern California sites, tidal creek and main channel habitats showed varying degrees of community overlap in their benthic assemblages (**Figure 4B-E)**, and the two habitat types only exhibited significantly different alpha diversity within one estuary (Mugu Lagoon; **Figure 4A**). Previous meiofauna studies have revealed a high degree of patchiness in benthic assemblages located a few meters apart within an estuary, with communities strongly influenced by local salinity levels and sediment features (Fais et al., 2020). Opposite sides of a tidal creek may also experience different erosion and accretion regimes, strongly influencing sediment water content, total organic carbon, and phaeopigment availability (Du et al., 2018), thus contributing to small-scale spatial variations in meiofaunal communities and turnover of dominant taxa. In our SONGS MMP dataset, proximity between sampling sites also may play a role as tidal creeks in some estuaries were much closer to main channel locations (**Figure 1**) and proximate sediment cores were often more similar to each other versus samples from the same habitat but collected farther away (**Figure S3**). It is likely that the unique hydrology of each SONGS MMP estuary, combined with microscale variations in sediment properties and nutrient availability, resulted in complex benthic community patterns which our study design was not able to disentagle.

Taken together, our 18S rRNA metabarcoding results focused on benthic microeukaryotic communities provide an ideal complement to annual biomonitoring data collections as part of the SONGS MMP effort in Southern California. Our first hypothesis also proposed that benthic eDNA data would be consistent with larger trends observed in traditional SONGS MMP biomonitoring datasets, and overall we find this to be true. In the annual monitoring report for 2019 (the year we collected parallel benthic eDNA samples), San Dieguito Lagoon exceeded absolute performance standards for tidal prism, topography, plant reproductive success, and exotic species, but failed to meet habitat area targets for minimum salt marsh acreage (Page et al., 2020). In addition, some relative performance standards were met and San Dieguito exhibited water quality, bird species richness, fish density, algal cover and *Spartina* canopy architecture similar to the three other reference estuaries. However, restored habitats at San Dieguito failed some biological performance standards for species richness (fish and macroinvertebrates) and invertebrate density across both tidal creek and main channel habitats (Page et al., 2020). The SONGS MMP reported lowest macroinvertebrate density and richness in San Dieguito and Tijuana estuaries, which is consistent with our benthic eDNA results showing very low relative abundance of polychaetes and nematodes at both of those sites. Although eDNA data is considered only semi-quantitative (as intragenomic rRNA variation and PCR amplification can skew inferences of organismal abundance (Deiner et al., 2017; Pereira et al., 2020), our data supported traditional SONGS MMP macrofauna analyses using microscopy and species counts. Furthermore, nematode abundances mirrored polychaete patterns, supporting the utility of this phylum as an equally informative meiofaunal bioindicator if using relative abundance data from benthic eDNA. The present eDNA dataset also provided clear evidence of ecosystem degradation in Tijuana estuary (heavy metal pollution), questioning the utility of this reference site. The SONGS MMP has recently acknowledged this ecosystem degradation and has swapped Tijuana for nearby Los Peñasquitos Lagoon as a replacement reference estuary as of 2024 (Beheshti et al., 2026). Water and sediment eDNA data provide complementary information about biological communities in dynamic estuarine habitats, and previous studies have emphasized the necessity of collecting both water and benthic eDNA data for holistic biomonitoring of brackish ecosystems subjected to ongoing anthropogenic impacts (Pansu et al., 2025). The present study confirms the utility of benthic eDNA, with data from microeukaryotes greatly expanding the ecosystem insights obtained from estuarine biomonitoring.

Tidal wetlands are complex ecosystems, and the present benthic eDNA study provides powerful insights into community assemblages and anthropogenic impacts in Southern California estuaries. However, a number of caveats remain. First, it was not possible to disentangle all factors which led to community separation (e.g. distinct tidal creek and main channel habitats in Mugu Lagoon) or overlap (e.g. benthic assemblages overlapping in Mugu and Carpinteria in nMDS plots). Estuaries in the same geographic region often exhibit site-specific clustering of overall biological assemblages recovered from eDNA analyses (Chariton et al., 2015; Pansu et al., 2025; Suzzi et al., 2023), and when estuary assemblages do overlap it may be attributed to a combination of environmental factors or taxon-specific environmental drivers which may vary across estuarine microhabitats. For example, crustaceans assemblages in the water column are structured by temperature, pH, and dissolved oxygen, while crustaceans in estuarine sediments are instead influenced by percentage of silt/clay and total phosphorus (Pansu et al., 2025). Furthermore, latitudinal gradients may also impact estuarine biodiversity, with one previous eDNA study suggesting that sediment eukaryotic richness decreases towards lower latitudes in the tropics (Bracewell et al., 2026). Our study region in Southern California is also located near a well-described biogeographic break point at Point Conception, where convergence of warm and cold water currents is known to genetically structure populations of pelagic vertebrates as well as benthic invertebrates (Bernardi et al., 2003; Burton, 1998; Johansson et al., 2015; Peterson et al., 2013; Riginos, 2005), although recent eDNA metabarcoding approaches have suggested that Point Conception may have a weaker effect on marine community structure than previously thought (Pitz et al., 2020). The two most disturbed estuaries in our study (San Dieguito and Tijuana) were also located at the lowest latitudes, although the geographic distance from the northern sites (Carpinteria and Mugu) was only two degrees latitude. Future studies that add on benthic eDNA from Los Peñasquitos Lagoon, the new SONGS MMP reference site that replaced Tijuana in 2024, will provide better comparisons on regional biodiversity patterns and biogeographic trends across natural estuaries in Southern California.

Despite these unknowns, it is clear that benthic eDNA metabarcoding offers significant promise for accelerating estuarine biomonitoring. Benthic microeukaryotes appear to overcome the “estuarine quality paradox” (Dauvin, 2007; Elliott & Quintino, 2007), and the bioindicator ASVs recovered in this study were capable of detecting both physical disturbance and chemical pollution in estuaries. Microeukaryotes and metazoan meiofauna offer many advantages over macrofaunal organisms used in traditional biomonitoring approaches, as these small taxa are more species rich and exhibit a wider range of life histories and ecological niches (Austen & Warwick, 1989; Kennedy & Jacoby, 1999; Ridall & Ingels, 2023). Previous eDNA studies have identified the utility of benthic ciliates for salmon aquaculture biomonitoring (Stoeck et al., 2018) and detected the disappearance of sediment bryozoan assemblages as a result of bottom trawling in heavily fished areas (Good et al., 2022). Similarly, unique estuarine signatures of foraminifera as well as examination of living forams versus dormant propagule stages have provided useful insights on environmental conditions across estuarine mudflats (Singer et al., 2023). In the present study, gastrotrichs, ostracods, and nematodes appear especially promising as metazoan eDNA bioindicators in estuaries, supporting decades of morphological studies documenting rapid ecological responses in these taxa (Hummon et al., 1990; Ridall & Ingels, 2021; Tan et al., 2021; Todaro et al., 2019; Yasuhara et al., 2012) and recent eDNA biomonitoring studies which have confirmed the utility of these sentinel taxa in estuaries worldwide (Chariton et al., 2010, 2015). Unfortunately, most of these small taxa are poorly represented in public sequence databases and the vast majority of species detected with eDNA approaches lack formal taxonomic descriptions (Bik et al., 2012; De Santiago et al., 2025). Many of the statistically significant bioindicator ASVs we recovered in the present study were unidentified below the order or family level (particularly for estuarine diatoms within the Mediophyceae and Bacillariophyceae), and there is a pressing need to link these environmental ASVs with formal species in order to facilitate cross-study comparisons and understand species-specific environmental responses. Furthermore, eDNA taxonomic assignments do not necessarily reflect true phylogenetic relationships, for example in nematodes where several orders, families, and even genera defined using morphological taxonomy are now known to be polyphyletic in molecular frameworks (Ahmed et al., 2022; Ahmed & Holovachov, 2020, 2021). Future studies should focus on constructing robust molecular reference databases for estuarine ecosystems, with emphasis on generating DNA barcodes for local fauna, as regionally curated reference libraries have been shown to outperform global databases (Zhou et al., 2025). In addition, future work should aim to link eDNA data with morphological and phylogenetic information about key bioindicator taxa, so that ASVs can be contextualized and linked to traditional microscopy-based ecosystem studies, including “reverse taxonomy” approaches that work backwards from molecular data (Šamulková et al., 2025). Benthic eDNA is a cost-effective biomonitoring tool that is now being applied to track ecosystem impacts in coastal estuaries down to the deep-sea (Damm et al., 2026; Lejzerowicz et al., 2021; Pansu et al., 2025; Singer et al., 2023), but sustained efforts are needed to integrate eDNA data into longstanding biomonitoring programs and ensure that field and analysis approaches meet the specific needs of environmental managers and policymakers (Nagarajan et al., 2022).

## Acknowledgements

Funding for this study was provided by a National Science Foundation CAREER award (DEB-2144304) to HMB at UGA, and a California Sea Grant New Faculty Award to HMB at UC Riverside. This publication was prepared by Holly Bik under California Sea Grant College Program Project R/HCE-08 (New Faculty Award NA18OAR4170073). The statements, findings, conclusions and recommendations are those of the authors and do not necessarily reflect the views of California Sea Grant, state agencies, NOAA or the U.S. Dept. of Commerce. TJP acknowledges the Office of Research at KSU for internal support. We also acknowledge the Georgia Genomics and Bioinformatics Core (GGBC, UGA, RRID:SCR_010994) and the Georgia Advanced Computing Resource Center (GACRC) at UGA (https://gacrc.uga.edu/) for computational resources that have contributed to the results in this publication. We also thank Alejandro De Santiago and Hannah Kissinger for assistance with fieldwork and sample collection.

## Author Contributions

HMB, EDS, and ST conceived and designed of the study; MMB and TJP carried out field sampling and molecular wet lab protocols and MMB led the bioinformatics data analysis; MMB, HMB, ST, and JCT guided data analysis and interpretation of data; MMB and HMB wrote the manuscript and all authors provided edits and comments on manuscript drafts.

## Data Availability

Raw metabarcoding data generated by the Georgia Genomics and Bioinformatics Core (GGBC) were deposited in the NCBI Sequence Read Archive (BioProject: XXXXXX). All bioinformatics scripts used for data analysis in this study have been deposited on GitHub (XXXXXX).

## Supplemental Material

### Supplemental Tables

**Table S1:** Sediment environmental properties across SONGS sampling locations. For each site, three sediment samples were collected.

**Table S2:** Sequencing depth and quality-control summary for SONGS 18S rRNA metabarcoding libraries. (**A**) Dataset-wide summary of sequence reads retained through DADA2 processing, decontamination, removal of control libraries, and taxonomic filtering. (**B**) Library-level sequencing depth and ASV counts for all 1,331 sequenced libraries, including 1,296 sediment libraries and 35 controls. The nine technical libraries associated with each biological sediment sample were subsequently merged into 144 biological samples for downstream analyses.

**Table S3:** PERMANOVA results for benthic eDNA community composition across estuaries and habitats. Results include (**A**) global effects of estuary, habitat, and the estuary × habitat interaction, (**B**) pairwise comparisons among estuaries, and (**C**) habitat effects evaluated within each estuary. Pairwise p-values were adjusted using the Benjamini–Hochberg (BH) method.

**Table S4:** dbRDA analysis of benthic eDNA community composition and sediment environmental variables. Results include (**A**) the forward-selected environmental model and partial model controlling for estuary, (**B**) the proportion of constrained variation explained by the first two dbRDA axes, and (**C**) sequential tests of environmental predictors after accounting for estuary identity.

**Table S5:** Alpha diversity comparisons among SONGS estuaries and habitats. Results include aligned rank transform analyses, significant pairwise comparisons, and estuary-level summaries for Shannon diversity and evenness. Observed ASV richness and Inverse Simpson diversity were additionally evaluated using a sequencing-depth sensitivity dataset retaining samples with at least 50,000 reads. Pairwise p-values were adjusted using the Benjamini–Hochberg method.

**Table S6:** Differentially abundant benthic eDNA ASVs associated with San Dieguito and Tijuana. ALDEx2 analyses compared each focal estuary with the pooled remaining three SONGS MMP estuaries. The table summarizes the number of significant ASVs representing major microeukaryote groups in each comparison and lists the ASVs displayed for San Dieguito and Tijuana. Positive effect sizes indicate greater relative abundance in the focal estuary, whereas negative values indicate greater relative abundance in the pooled comparison estuaries.

### Supplemental Figures

**Figure S1:**
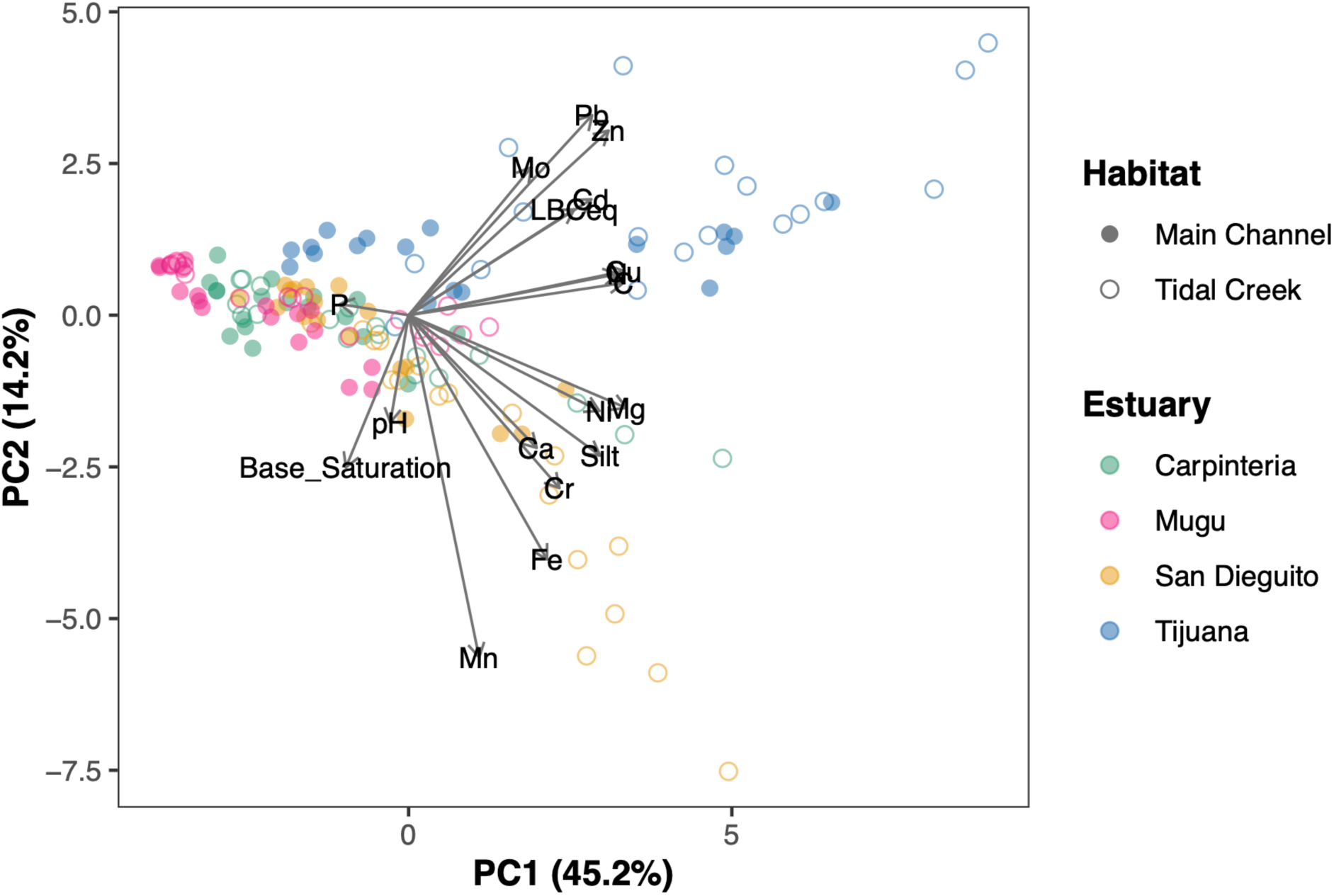
Principal component analysis of sediment environmental variables across estuarine samples. Principal component analysis (PCA) of sediment environmental variables after removal of highly correlated predictors (Pearson correlation ≥ 0.9). Points colored by estuary and shaded by habitat. Arrows indicate the direction and relative contribution of environmental gradients to among-sample variation.

**Figure S2:**
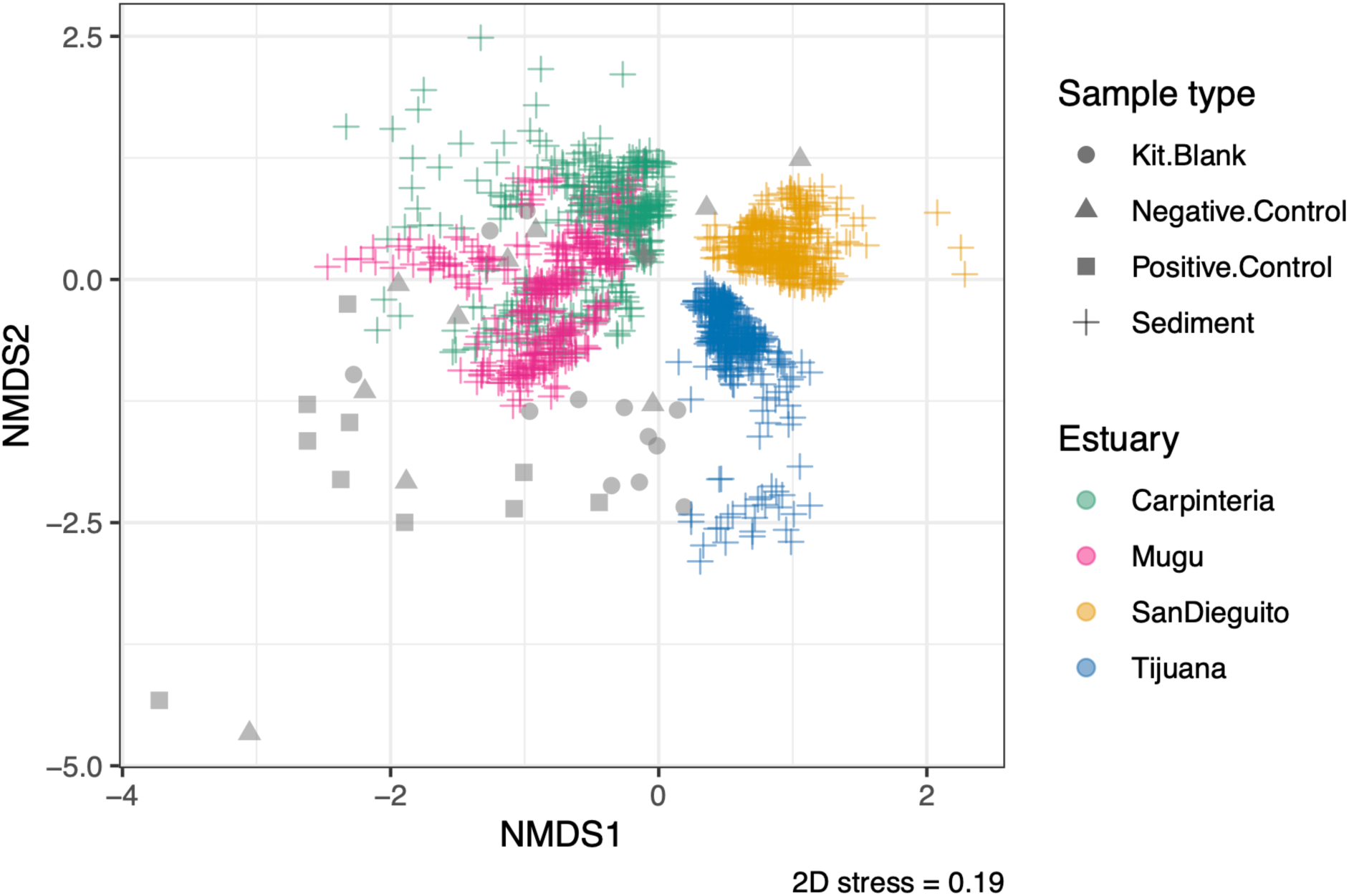
Control samples grouped separately in nMDS ordinations of unmerged benthic eDNA samples. Non-metric multidimensional scaling (nMDS) ordination of Hellinger-transformed sequence data was generated using Bray–Curtis dissimilarities. Sediment samples are colored by estuary, while symbols indicate sediment samples, extraction blanks, negative controls, and positive controls. Samples are shown prior to technical-replicate merging.

**Figure S3:**
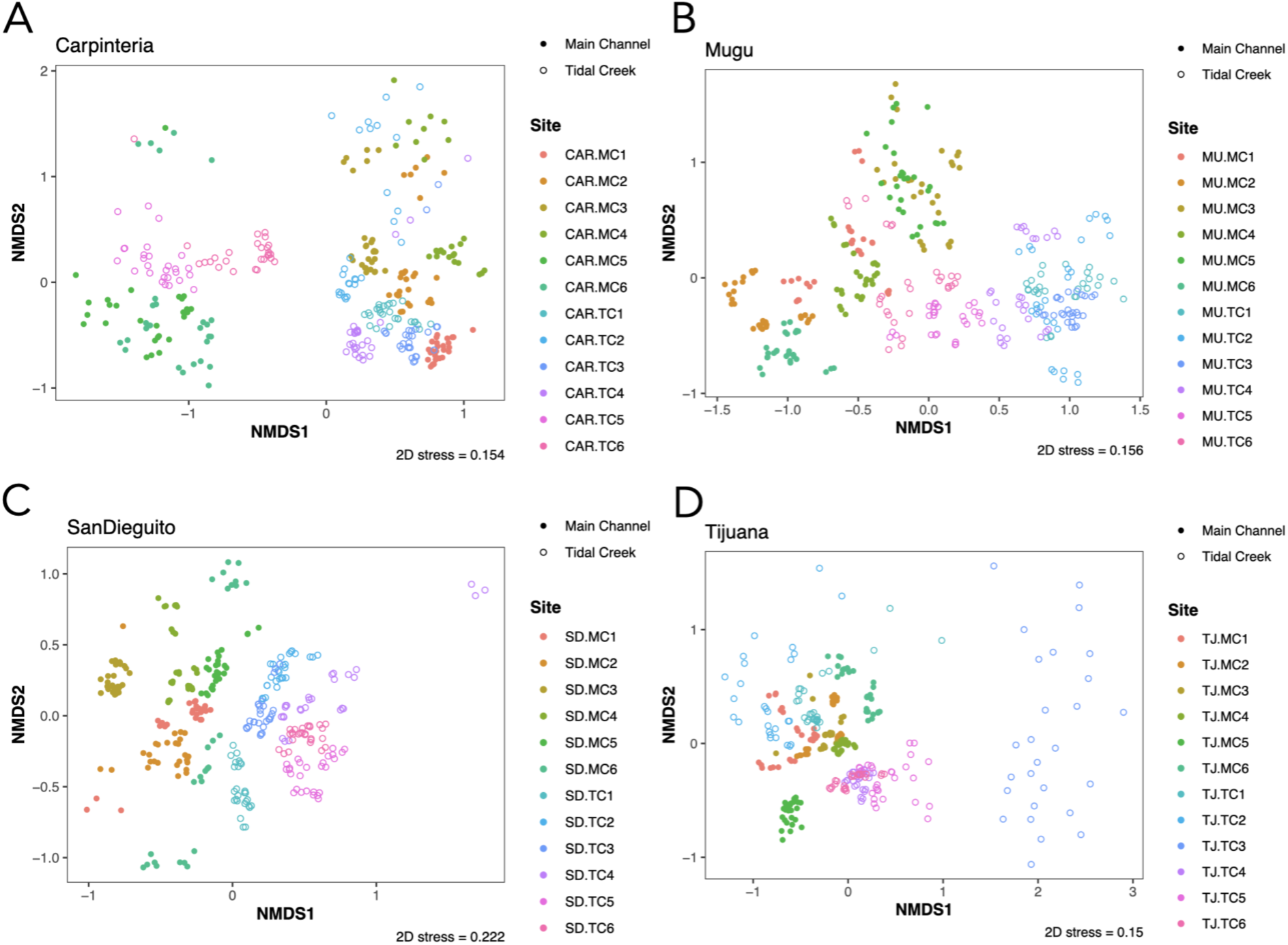
Within-estuary nMDS ordinations of unmerged benthic eDNA communities. Non-metric multidimensional scaling (nMDS) ordinations of Hellinger-transformed benthic eDNA communities were generated separately for each estuary using Bray–Curtis dissimilarities. Panels show replicate-level community structure before merging biological push cores, DNA extraction replicates, and technical PCR replicates for (**A**) Carpinteria, (**B**) Mugu, (**C**) San Dieguito, and (**D**) Tijuana. Data points are colored by sample sites within each estuary, and location names correspond to the map locations depicted in Figure 1. Points represent individual unmerged samples and are shaded by habitat, with filled circles indicating Main Channel samples and open circles indicating Tidal Creek samples. Stress values are shown within each panel.

**Figure S4:**
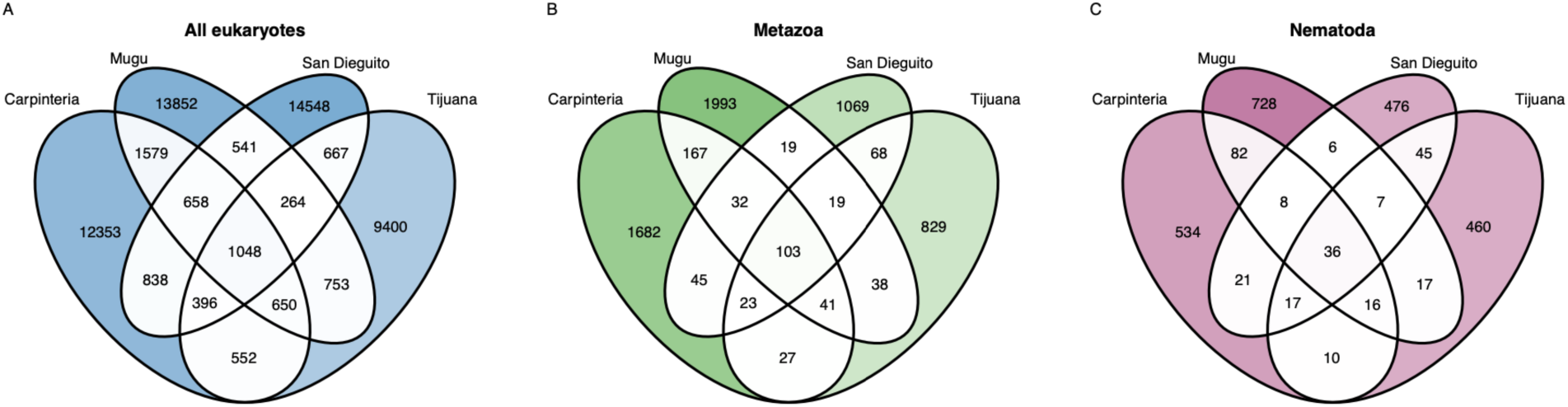
Shared and unique ASVs recovered across estuaries for all eukaryotes, Metazoa, and Nematoda. Venn diagrams show the number of exact ASVs shared among Carpinteria, Mugu, San Dieguito, and Tijuana for all eukaryotes (**A**), Metazoa (**B**), and Nematoda (**C**). Numbers within each section indicate ASVs unique to an estuary or shared among combinations of estuaries.

**Figure S5:**
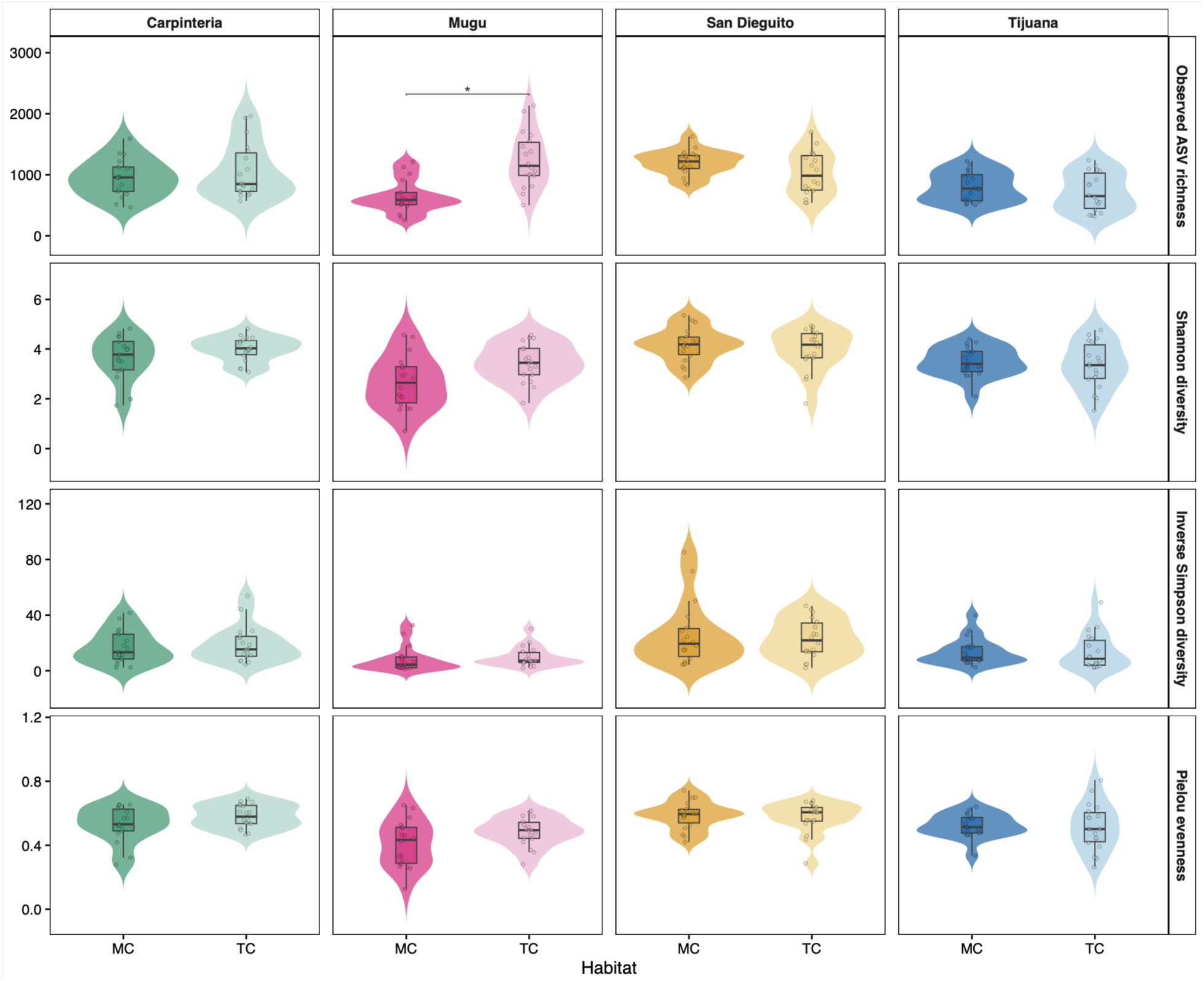
Alpha diversity metrics by habitat within each estuary. Violin plots show Observed ASV richness, Shannon diversity, Inverse Simpson diversity, and Pielou Evenness for Main Channel (MC) and Tidal Creek (TC) samples within each estuary. Metrics were calculated from the sequencing-depth sensitivity dataset, retaining biological samples with at least 50,000 reads. Aligned rank transform models did not detect a significant overall habitat effect for alpha diversity, although an estuary × habitat interaction was detected for Observed richness.

**Figure S6:**
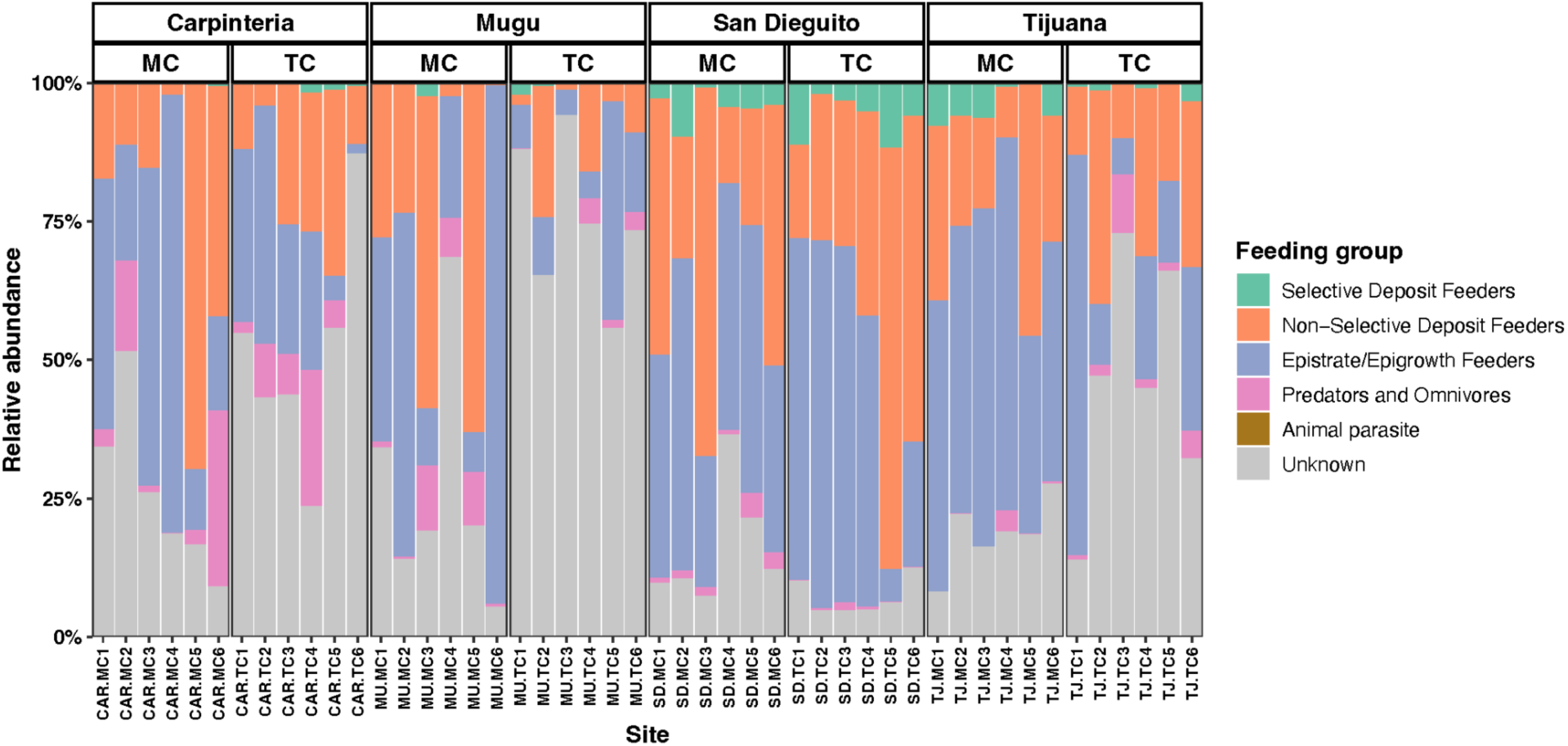
Nematode feeding group composition across sites. Stacked bar plots show the relative abundance of nematode feeding groups across sites within each estuary and habitat. Nematode feeding groups according to Wieser (1953) were assigned using available genus-level taxonomy from the merged, contaminant-filtered nematode ASV table. Taxa without feeding-group assignments were retained as “Unknown.”

**Figure S7:**
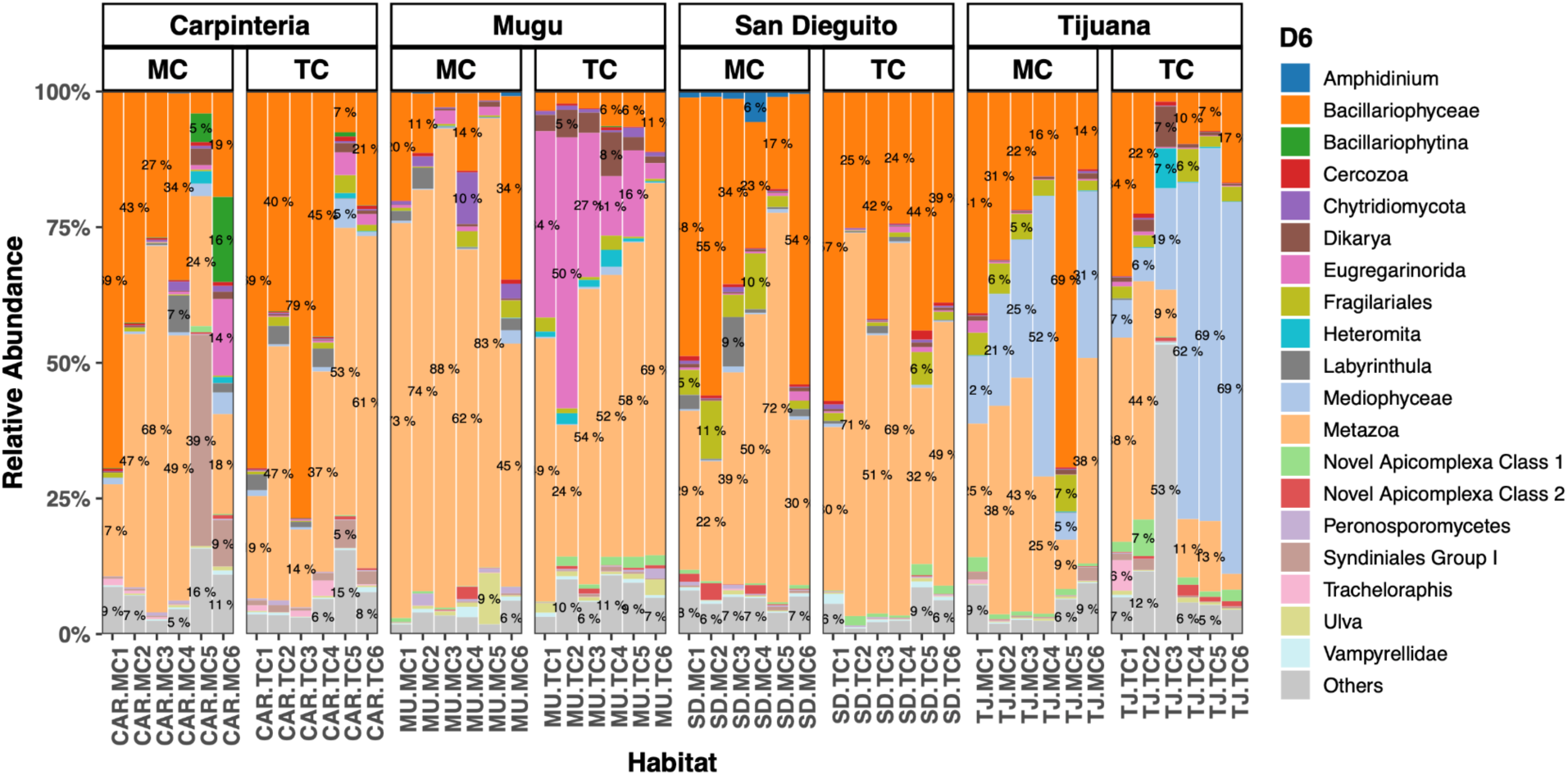
Eukaryotic taxonomic assemblages across sampling sites, habitats, and estuaries. Stacked bar plots show the relative abundance of the 20 most abundant eukaryotic taxonomic groups across benthic 18S eDNA datasets at Carpinteria, Mugu, San Dieguito, and Tijuana estuaries. Sites are grouped by Main Channel (MC) and Tidal Creek (TC) habitat within each estuary. Taxonomic groups correspond to major eukaryotic lineages (D6 level of ASV taxonomy assignments), and lower-abundance taxonomic groups are combined as “Others.”

**Figure S8:**
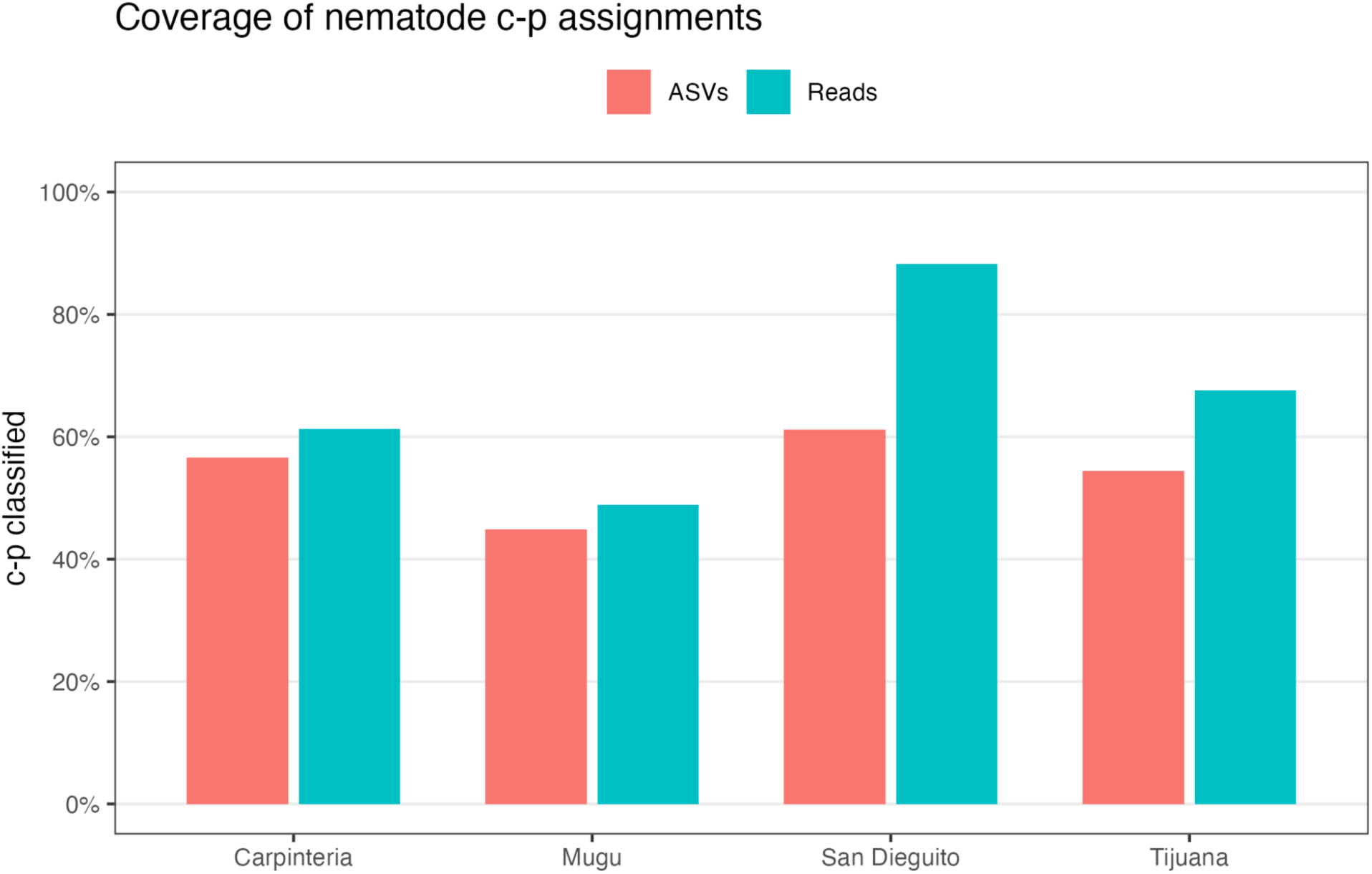
Coverage of nematode colonizer–persister (c–p) assignments varies among estuaries. Bars show the proportion of nematode ASVs and sequence reads that could be assigned to a c–p category in Tijuana, Carpinteria, Mugu, and San Dieguito. Classification coverage was calculated from the merged, contaminant-filtered nematode ASV table using the available taxonomic assignments and c–p trait lookup using the MarNemaFunDiv (Dache et al. 2025). San Dieguito showed the highest classification coverage, particularly by sequence reads, whereas Mugu showed the lowest coverage for both ASVs and reads. These differences indicate variation among estuaries in the proportion of nematode diversity and sequence abundance represented by taxa with supported c–p assignments.

**Figure S9:**
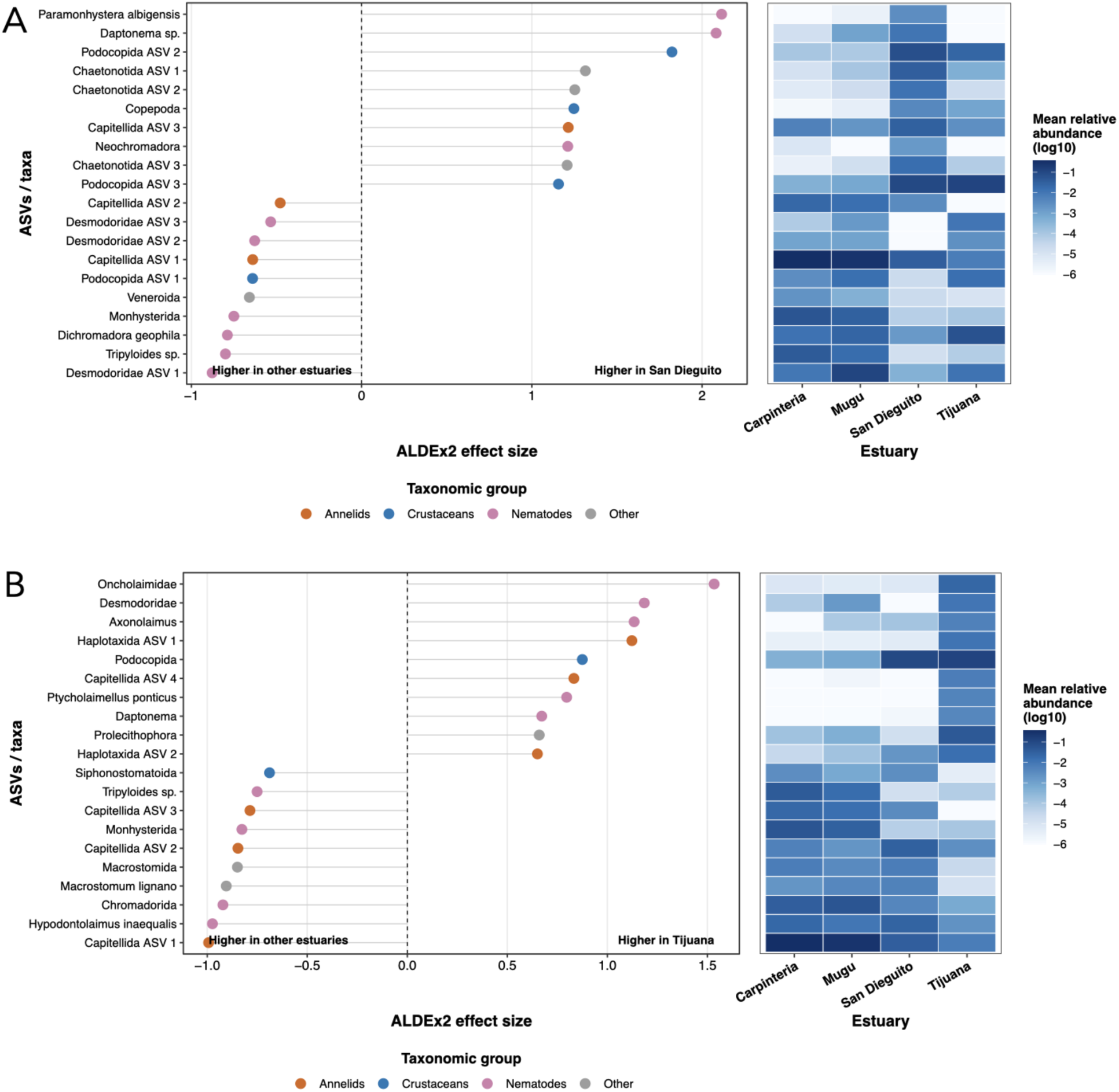
Metazoan bioindicator ASVs of habitat restoration and pollution. Differentially abundant Metazoan ASVs identified as bioindicators of estuary restoration in San Dieguito Lagoon (**A**) and polluted habitats in Tijuana Estuary (**B**). Metazoan taxa represent the ASVs with the strongest ALDEx2 effect sizes identified for the selected estuary versus the remaining SONGS MMP sites, with positive ALDEx2 values indicating greater relative abundance in the selected estuary and negative values indicating greater relative abundance in the other estuaries. Points are colored by broad taxonomic affiliation. The heatmap shows mean relative read abundance on a Log_10_ scale. All displayed ASVs were significant after Benjamini–Hochberg correction.

**Figure S10:**
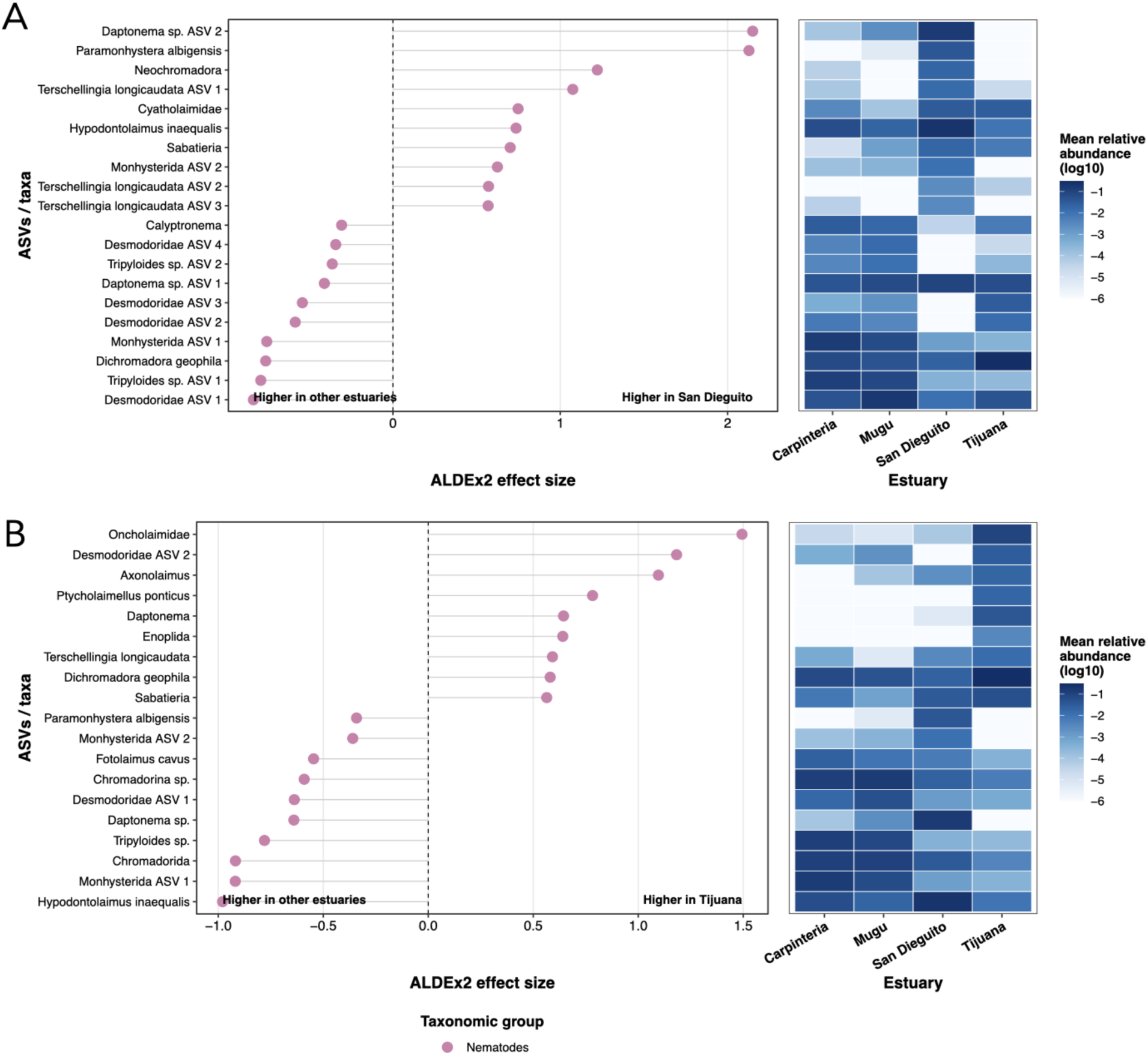
Nematode bioindicator ASVs of habitat restoration and pollution. Differentially abundant nematode ASVs identified as bioindicators of estuary restoration in San Dieguito Lagoon (**A**) and polluted habitats in Tijuana Estuary (**B**). Nematode taxa represent the ASVs with the strongest ALDEx2 effect sizes identified for the selected estuary versus the remaining SONGS MMP sites, with positive ALDEx2 values indicating greater relative abundance in the selected estuary and negative values indicating greater relative abundance in the other estuaries. Points are colored by broad taxonomic affiliation. The heatmap shows mean relative read abundance on a Log_10_ scale. All displayed ASVs were significant after Benjamini–Hochberg correction.

